# Radiation-programmable T cells with cytoprotective armoring

**DOI:** 10.64898/2026.12.29.777170

**Authors:** Charlotte L. Chen, Dimitrios Zannis, Courtney Tamaki, Emily Irish, Wade T. Johnson, I-Ching Wang, Violet Hering, Zerong Ma, Eshaan Dhaliwal, Tyler H. Bearchild, Maxwell G. Foisey, Kole T. Roybal, Greg M. Allen, S. John Liu, Nam Woo Cho

## Abstract

Engineered T cells directly controlled by precision radiation could transform the combination of cellular therapy and radiotherapy, but are constrained by T cell survival after irradiation. Here, we develop RADiAtion-Controlled Lymphocytes (RADACL), a modular radio-genetic platform that couples radiation-inducible therapeutic activity and cytoprotective armoring. Synthetic DNA damage-responsive promoters assembled from p53 response elements derived from *FDXR*, a radiation biodosimetry gene, drove dose-dependent expression of both chimeric antigen receptors (CARs) and interleukin-2 superkine (sIL-2) in primary human T cells. Radiation-induced sIL-2 production from the armoring module enabled post-irradiation T cell survival and proliferation, thereby supporting radiation-inducible, CAR-dependent tumor killing encoded by the cytotoxic therapeutic module during repeat irradiation and tumor rechallenge. The modular design accommodated distinct CAR targets and receptor architectures, as well as cytoprotective sIL-2 delivered through co-transduction with the CAR module or through separately engineered cells in mixed populations. Following local T cell delivery in mice bearing bilateral tumors, focal irradiation preferentially enriched RADACL-T cells at treated sites over a three-week course of repeated irradiation and improved tumor control. Systemically administered RADACL-T cells likewise accumulated preferentially at irradiated tumors and enabled deployment of a HER2 CAR which is toxic when constitutively expressed. By integrating radiation-controlled cytoprotective armoring and CAR expression, RADACL preserves the cells required to execute sustained antigen-directed tumor killing, and establishes a foundation for longitudinal programming of living T cell therapeutics placed under radiation control.

## Main Text

CAR-T cell efficacy in solid tumors is hindered by barriers to T-cell persistence and function^1^, but increasing therapeutic potency can exacerbate toxicity from unintended immune activation^2,3^. Elegant synthetic circuit designs have enabled preservation of potent antigen-directed tumor killing while restricting activity elsewhere via orthogonal control over CAR activation^4–10^. Among control signals, radiation therapy offers a distinct opportunity to command a major cancer therapeutic – capable of delivering precise ionizing energy anywhere in the body – as an instruction for cellular control. To this end, radiation-responsive promoters can harness this widely utilized tumor-directed treatment to concurrently regulate therapeutic gene expression in irradiated cells^11–13^. Recently, radiation-inducible tumor necrosis factor release from T cells with constitutive CAR expression demonstrated localized cytokine delivery and enhanced antitumor activity^14^. However, using radiation to control antigen-directed T cell activity itself presents a therapeutic paradox because radiation also impairs the survival and proliferative capacity of the exposed cells^14^.

IL-2 signaling has been shown to protect irradiated T cells from apoptosis^15^, and we hypothesized that controlled IL-2 cytokine support^4,16^ could preserve longitudinal programmability of T cells following radiation. Here, we developed RADACL, which leverages synthetic DNA damage-responsive promoters to place both sIL-2 and CAR expression under radiation control. In RADACL-equipped T cells (RADACL-T), radiation induced both programs, coupling post-irradiation survival with maintenance of CAR-dependent tumor killing through repeat irradiation and tumor rechallenge without exogenous cytokine supplementation. *In vivo,* tumor-directed radiation preferentially enriched RADACL-T cells over a three-week course of repeated radiation and enhanced control of irradiated tumors. Radiation-inducibility also enabled systemic deployment and activation of a CAR that causes toxicity when constitutively expressed. By encoding post-irradiation cellular support, we establish a modular platform that harnesses tumor-directed radiotherapy for sustained, precision therapeutic programming of engineered lymphocytes.

We constructed synthetic promoters containing a p53 response element (p53RE-F) from the proximal promoter of *FDXR*, a leading gene expression biomarker of radiation exposure in humans^17,18^ **(Fig. 1a and Extended Data Fig. 1a).** p53RE-F concatenation with interelement spacers upstream of a minimal cytomegalovirus (minCMV) promoter drove radiation dose- and element copy number-dependent increases in reporter blue fluorescent protein (BFP) expression in primary human CD8^+^ T cells **(Fig. 1b and Extended Data Fig. 1b-d).** Reporter induction peaked then declined over 8 days following radiation, and could be re-induced after a second exposure **(Fig. 1c-e).** The p53 activator nutlin, as well as the DNA damage-inducing chemotherapeutic cisplatin, also stimulated reporter expression **(Extended Data Fig. 2a, b).** The p53RE-Fx8 architecture provided the best radiation-inducible performance compared to analogous circuits constructed with other high-affinity p53REs from the promoters of other p53-responsive genes by combining low baseline circuit activation with high radiation inducible BFP expression **(Extended Data Fig. 2c, d).** The p53RE-Fx8 promoter also operated in mouse CD8^+^ T cells as well as human primary natural killer cells **(Extended Data Fig. 2e, f).** We selected the p53RE-Fx8 architecture for subsequent functional engineering.

**Figure 1.**
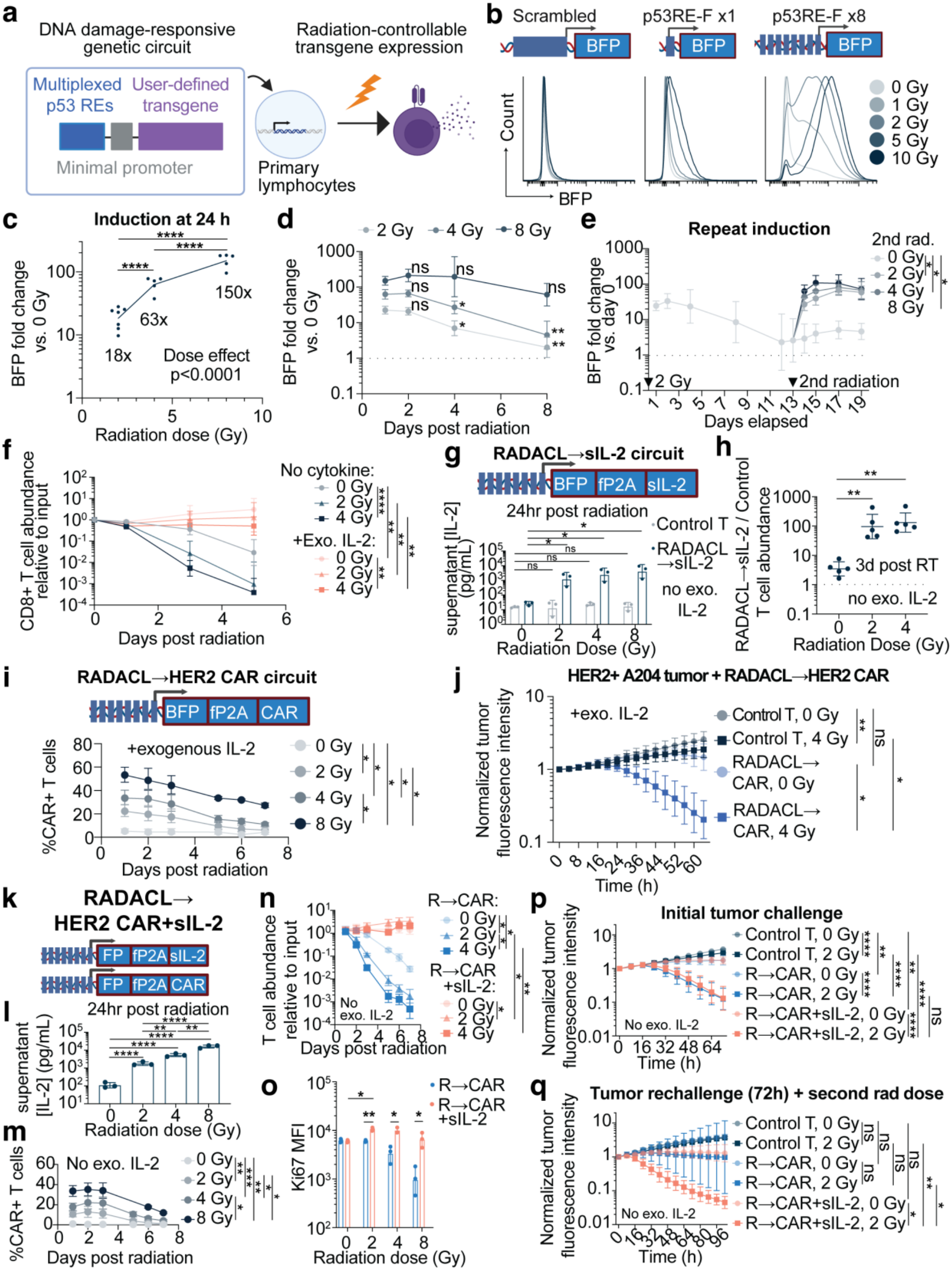
RADACL circuits control T cell support and tumor killing following irradiation. a, RADACL uses tandem p53 response elements and a minimal promoter to control transgene expression in primary lymphocytes. Created in BioRender. Cho, N. W. (2026) https://BioRender.com/57spd9o. **b,** BFP expression from scrambled reporters or reporters with one or eight p53RE-F (p53 response element from *FDXR*) elements in lentivirally transduced human CD8^+^ T cells. Representative histogram from one of two independent experiments. **c,** BFP induction at 24 h relative to 0 Gy. n=7 (2 Gy), and n=5 (4 and 8 Gy) independent experiments, with mixed-effects model of log10-transformed data with Tukey’s multiple comparisons. **d,** BFP induction over 8 days after radiation. 5 independent experiments with two-way RM ANOVA with Dunnett’s multiple comparisons vs. day 1 within each dose. **e,** BFP induction after repeat irradiation. 3 independent experiments with one-way RM ANOVA of log10(re-induction AUCs) with Dunnett’s multiple comparisons. **f,** CD8^+^ T-cell abundance with or without exogenous IL-2 in culture. 3 independent experiments with two-way repeated measures ANOVA then Tukey multiple comparisons of log10-transformed day 5 abundances. **g,** RADACL→sIL-2 design (v1) and supernatant IL-2 quantified 24h post radiation without exogenous IL-2. 3 independent experiments with two-way RM ANOVA with Sidak multiple comparisons of log10 transformed values. **h,** RADACL→sIL-2 CD8^+^ T-cell abundance relative to control-T cells 3 days after irradiation without exogenous IL-2. 5 independent experiments analyzed by one-way RM ANOVA of log10-transformed ratios with Dunnett’s tests against 0 Gy. **i,** RADACL→HER2 CAR design and surface CAR expression with exogenous IL-2. 3 independent experiments with one-way RM ANOVA of AUCs with Tukey’s multiple comparisons tests. **j,** A204-HER2OE tumor fluorescence during coculture with RADACL→HER2 CAR CD8^+^ T cells. 4 independent experiments with two-way RM ANOVA of AUCs with Fisher’s post hoc tests. **k-m,** RADACL→HER2 CAR plus RADACL→sIL-2(v4) circuit co-transduction design (k) and quantification of supernatant IL-2 (l) and CAR expression (m). 3 independent experiments with one-way RM ANOVA of concentrations (l) or AUCs (m) with Tukey’s multiple comparisons. **n,** T-cell abundance following radiation of RADACL→HER2 CAR alone vs. RADACL→HER2 CAR+sIL-2(v4) cells. 3 independent experiments with two-way RM ANOVA of AUCs with Tukey’s multiple comparisons, showing significant tests. **o,** Ki-67 MFI of cells from (n) on day 7 after irradiation. 3 independent experiments with two-way RM ANOVA of log10-transformed MFI with Sidak multiple comparisons, displaying significant tests. **p, q,** A204-HER2OE tumor fluorescence during co-culture of indicated T cells during initial (p) or second (q) tumor challenge after 3 days with the same radiation dose (0 or 2 Gy) at each challenge. 3 independent experiments with two-way RM ANOVA of AUCs with Sidak multiple comparison tests. Bar and error represent geometric mean±geometric SD. BFP, blue fluorescent protein; FP, fluorescent protein; RM, repeated measures; sIL-2, IL-2 superkine; fP2A, furin cleavage site–P2A linker; AUC, area under curve; exo., exogenous; R, RADACL; MFI, median fluorescence intensity. *p<0.05; **p<0.01; ***p<0.001; ****p<0.0001

Next, we determined the impact of IL-2 on post-irradiation T cell survival and proliferation. Without exogenous IL-2, irradiation markedly reduced T cell abundance, whereas culture with recombinant IL-2 maintained 100 to 1000-fold more live and proliferating cells after 2 or 4 Gray (Gy) in a JAK1/3-dependent manner **(Fig. 1f and Extended Data Fig. 3a-e).** T cell support occurred across a broad range of IL-2 concentrations, and was most prominent in combinations containing IL-2 or IL-15 **(Extended Data Fig. 3f, g).** Bulk transcriptomic analyses 2 hours after 2 Gy showed strong p53 transcriptional responses alongside cytokine-associated proliferative state and anti-apoptotic genes *BCL2* and *BCL2L1,* suggesting pro-survival cellular support amidst a concurrent p53 response **(Extended Data Fig. 4a-f).**

To encode this support in T cells, we placed the IL-2 superkine (sIL-2)^19^ under radiation control using the p53RE-Fx8-minCMV promoter (RADACL→sIL-2) and achieved radiation dose-dependent production of intracellular and secreted IL-2 in the absence of exogenous cytokine **(Fig. 1g and Extended Data Fig. 5a, b).** RADACL→sIL-2-armored T cells demonstrated post-irradiation survival, maintaining greater than 100-fold cell abundance compared to unarmored cells **(Fig. 1h, Extended Data Fig. 5c, d).**

We also placed CAR expression under radiation control to evaluate radiation-inducible cytotoxic function. In the presence of exogenous IL-2, radiation induced surface HER2-CAR expression and promoted killing of HER2-overexpressing A204 tumor cells (A204-HER2OE) by RADACL→HER2 CAR-T cells **(Fig. 1i, j).** Radiation also enhanced antigen-dependent killing of CD19-overexpressing A549 tumor cells (A549-CD19OE) by RADACL→CD19 CAR-T cells **(Extended Data Fig. 6a).** Increasing p53RE-F copy number to sixteen increased basal killing without radiation, revealing a tradeoff between inducible output and basal activity **(Extended Data Fig. 6b, c).**

We then constructed RADACL-T cells with both radiation-inducible CAR expression and radioprotective armoring. Co-transduction of RADACL→sIL-2 and RADACL→CAR circuits maintained concurrent circuit output **(Fig. 1k-m),** and significantly increased post-radiation T cell survival and proliferation **(Fig. 1n, o)** relative to RADACL→CAR only cells. Although RADACL→CAR-only cells or constitutive CAR-expressing cells were capable of initial tumor killing, RADACL→CAR+sIL-2 co-transduced cells demonstrated persistent tumor killing upon tumor rechallenge and a repeated dose of radiation **(Fig. 1p, q; Extended Data Fig 7a, b).** This combined RADACL architecture was also effective against endogenously expressed tumor targets, with RADACL→B7-H3 CAR+sIL-2 co-transduced cells demonstrating radiation-inducible killing of MES-SA uterine sarcoma cells **(Extended Data Fig. 7c).** Against endogenously B7-H3-expressing SJ-DIPG7 diffuse midline glioma cells, cotransduced RADACL→B7-H3 CAR+sIL-2 cells demonstrated greater radiation-inducible killing than RADACL→B7-H3 CAR alone, while separately transduced RADACL→sIL-2 cells also enhanced killing when mixed with RADACL→CAR cells **(Extended Data Fig. 7d, e)** demonstrating *in trans* post-irradiation support. Thus, RADACL→CAR+sIL-2 cells integrate robust post-irradiation cell support with inducible and repeatable antigen-directed tumor killing.

We next evaluated RADACL-T-cell behavior *in vivo* following stereotactic tumor-directed irradiation. We locally injected RADACL→HER2 CAR+sIL-2 cells adjacent to A204-HER2OE tumors and subsequently irradiated the tumors with one or two 4-Gy doses. Analysis of recovered T cells revealed radiation-inducible payload expression and a trend toward increased T-cell abundance following the second dose **(Extended Data Fig. 8a-d).** To determine spatial and longitudinal control of RADACL-T cells by tumor-directed radiation, bilateral A204-HER2OE xenografts were established followed by luciferase-labeled RADACL→HER2 CAR+sIL-2 T cell local injection adjacent to both tumors, then 4 Gy irradiation of only the right tumor on days 0, 7, and 14 **(Fig. 2a).** Bioluminescence imaging (BLI) and terminal frequency quantifications showed enhanced T cell abundance in irradiated tumors **(Fig. 2b-d).** Compared to control-T cells, RADACL→HER2 CAR+sIL-2 T cells induced preferential control of the irradiated tumor beyond the cytotoxic effect of radiation alone **(Fig. 2e-g).** RADACL→HER2 CAR-only T cells did not expand well *in vivo* although there was a trend toward tumor control **(Extended Data Fig. 8e-g).** This was consistent with moderate tumor control seen against A549-CD19OE xenografts, where RADACL→CD19 CAR alone T cells delivered locally to the tumor followed by 4 Gy tumor-directed radiation delayed tumor growth **(Extended Data Fig. 8h, i).** We analyzed RADACL→HER2 CAR+sIL-2 T cells from day 20 tumors by flow cytometry, which revealed enrichment of CD45RO^+^CCR7^+^ central memory-like and CD45RA^+^CCR7^+^ naïve-like T cells in the irradiated tumor, phenotypes associated with enhanced expansion and persistence potential in prior CAR-T cell studies^20,21^ **(Fig. 2h, i and Extended Data Fig. 8j, k).** T cells with a PD-1^+^TIM-3^+^ exhausted-like phenotype were also diminished in the irradiated tumors **(Fig. 2j, k).** These data demonstrate that therapeutic radiation can spatially induce RADACL-T cell activity *in vivo*, coordinating antigen-directed tumor killing with support of the therapeutic T cell population.

**Figure 2.**
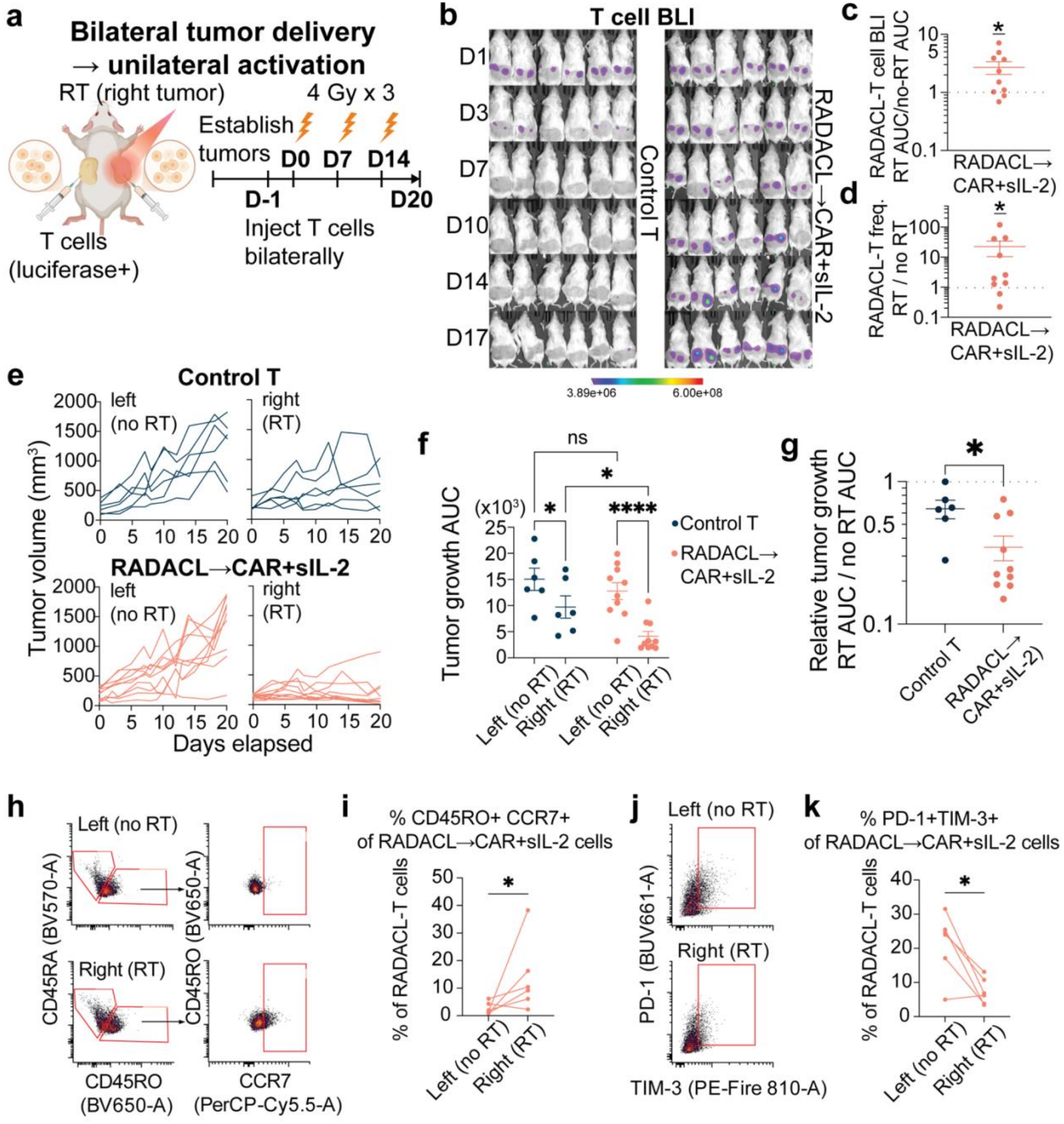
Control of RADACL-T activity *in vivo*. a, T cells were delivered locally to bilateral A204-HER2OE tumors, then right tumors received radiation on days 0, 7, and 14. RADACL-T cells were co-transduced with RADACL→HER2 CAR and RADACL→sIL-2(v3) alongside untransduced Control-T cells (n=6 mice in one experiment), or RADACL→HER2 CAR and RADACL→sIL-2(v1) (n=4 mice in one experiment). All T cells were also transduced with Luciferase-GFP. Created in BioRender. Cho, N. W. (2026) https://BioRender.com/q3ok4dm. **b,** T-cell BLI, n=6 mice per condition from one experiment. **c,d,** Irradiated/unirradiated ratios for T cell BLI AUC (c) and T cell frequency (% of singlets) in harvested tumors (d). One-sample t-test of log10-transformed values vs. no change. n=10 from two experiments. **e-g,** Individual tumor-growth trajectories (e), AUCs tested by two-way RM ANOVA with Fisher’s LSD post hoc testing (f), and irradiated/unirradiated ratios of tumor-growth AUCs (g). Welch’s t-test of log10-transformed values. n=6 control T from one experiment, n=10 RADACL-T from two experiments. **h-k,** Flow cytometry of RADACL→HER2 CAR+sIL-2 cells from day 20 left and right tumors with gating (h, j) and quantification among RADACL-T cells (i, k). n=6 from one experiment, with ratio-paired t tests. D, day. BLI, bioluminescence imaging. AUC, area under curve. Bars and error represent mean±SEM. *p<0.05; ****p<0.0001.

Finally, we tested whether systemically administered RADACL-T cells could be activated by focal irradiation while limiting the lung and heart off-tumor toxicity caused by constitutive expression of this HER2 DARPin CAR^22^. Mice bearing bilateral A204-HER2OE tumors received intravenous control T cells, constitutive CAR-T cells, or RADACL→HER2 CAR+sIL-2 T cells, with one tumor randomly assigned to receive focal irradiation in the radiation-treated cohorts **(Extended Data Fig. 9a).** All mice receiving constitutive CAR-T cells reached the weight-loss humane endpoint, including two mice with rapid-onset weight loss before randomization for radiation **(Extended Data Fig. 9b).** Histopathology revealed increased human CD45+ immune cell infiltration in the lungs of mice receiving constitutive CAR-T cells **(Extended Data Fig. 9c, d).** Following focal radiation, tumor-associated RADACL-T-cell-BLI was preferentially enriched at the irradiated site relative to the contralateral tumor, accompanied by reduced tumor growth **(Extended Data Fig. 9e-g)**. These results support the feasibility of systemic administration of RADACL-T cells bearing an otherwise toxic CAR, leveraging focal irradiation to program their activation.

RADACL addresses a central paradox of radiation-controlled cell therapy by encoding cytoprotective armoring for irradiated cells within the radiation-inducible circuit. Induction of sIL-2 alongside CAR expression protected T cell survival and extended tumor-killing capacity during rechallenge after repeat irradiation despite the absence of exogenous cytokine supplementation. The modular architecture accommodated distinct CAR target and receptor architectures, with cellular support delivered through co-transduced or mixed-cell configurations. *In vivo*, focal irradiation preferentially enriched RADACL-T cells and enhanced localized tumor control beyond the effect of therapeutic radiation alone. Further work will define circuit architectures and radiation schedules that best balance post-irradiation T cell persistence and tumor killing, including their effects on T-cell differentiation and longitudinal therapeutic function. Although RADACL-T cells enhanced local tumor control only at irradiated sites, defining the reach of induced payloads and the trafficking of activated cells will clarify the spatial extent of this control. Persistent cells that redistribute to distant tumors could also provide opportunities for reactivation through subsequent courses of focal irradiation.

Taken together, RADACL integrates cytoprotective armoring with radiation-controlled CAR expression to enable on-demand, antigen-directed tumor-killing function in irradiated T cells. This architecture creates an opportunity to spatially and temporally concentrate CAR activation at selected treatment sites, reducing off-tumor toxicity associated with constitutive receptor expression. Furthermore, integration with standard-of-care radiotherapy could uniquely couple direct tumor cytoreduction to targeted elimination of residual cancer cells, maximizing control of local and regional tumors treated with curative intent. Beyond CAR regulation, independently configurable cytoprotective and therapeutic modules in RADACL establishes a foundation for co-engineering the survival and diverse therapeutic activity of living T cells placed under radiation control.

## Methods

### RADACL construct design and cloning

RADACL constructs were generated by Gibson assembly using DNA fragments amplified from plasmids or synthesized DNA fragments (GenScript or Twist Bioscience). Unless otherwise specified, all constructs were cloned into a pHR’SIN:CSW backbone. PCR amplification was performed using Q5 Hot Start High-Fidelity 2X Master Mix (New England Biolabs, M0494S), and DNA fragments were assembled using NEBuilder HiFi DNA Assembly Master Mix (New England Biolabs, E2621S). Primers were designed and synthesized by Integrated DNA Technologies (IDT). Assembly products were transformed into NEB Stable Competent E. coli (New England Biolabs, C3040H). Transformants were plated on LB agar supplemented with carbenicillin (Thermo Fisher Scientific, AAJ6194903) and incubated overnight at 30 °C. Individual colonies were selected and inoculated for plasmid propagation. Plasmid DNA was purified by miniprep (New England Biolabs, T1110L) and submitted to QuintaraBio for Nanopore sequencing for sequence verification.

Designs of plasmid constructs are provided in Supplementary Table 1. For construction of *FDXR* promoter fragment-driven response element plasmids, the sequences spanning 85 bp (short), 577 bp (medium), or 1486 bp (long) upstream of the start codon of the human *FDXR* gene were cloned upstream of a tagBFP coding sequence with or without a minimal CMV promoter (minCMV) in a pHR’SIN:CSW vector backbone. Also included in the lentiviral RADACL response element plasmids is a PGK promoter that constitutively drives another fluorescent reporter (e.g. mCitrine) for identification of transduced cells. Scrambled promoters were generated using Shuffle DNA (https://www.bioinformatics.org/sms2/shuffle_dna.html). For construction of *FDXR* p53 response element-driven RADACL reporters, a 20 bp p53 response element located 24 nt upstream of the FDXR transcriptional start site (GGGCAGGAGCGGGCTTGCCC; p53RE-F) was cloned alone or in tandem with 8 bp inter-element spacers followed by a minimal CMV promoter and the tagBFP coding sequence. Alternative radiation responsive promoter constructs were generated by replacing the p53RE-F element with p53RE sequences identified from indicated radiation-responsive gene promoters. CD19 CAR designs used the FMC63 CD19 scFv binder with a second or third generation CAR design as specified in Supplementary Table 1. HER2 CAR designs used the anti-HER2 H10-2-G3 DARPin binder and a second generation 4-1BB/CD3z CAR. B7-H3 CAR designs used the 376.96 scFv binder and a second generation 4-1BB/CD3z CAR. Constitutive CAR constructs used the PGK promoter for constitutive expression. For RADACL→sIL-2 constructs, the IL-2 superkine^19^ (sIL-2) was cloned as the inducible payload. Luciferase or Luciferase-GFP plasmids used SFFV promoter-driven enhanced firefly luciferase. Throughout, bicistronic expression was accomplished using a furin-P2A sequence.

### Cell culture

#### A549, A204, and MES-SA cell culture

A549 cells (RRID:CVCL_0023) were cultured in F-12K medium (Kaighn’s modification of Ham’s F-12 medium; ATCC, 30-2004) supplemented with 10% fetal bovine serum (FBS; Omega Scientific, FB-02) and 100 U/mL penicillin–streptomycin (Pen/Strep; 10,000 U/mL, Gibco, 15-140-122). A204 cells (ATCC, HTB-82; RRID:CVCL_1058), a female rhabdomyosarcoma line, were provided by Dr. Kole Roybal (University of California, San Francisco) and were cultured in McCoy’s 5A medium (ATCC, 30-2007) supplemented with 10% FBS and 100 U/mL Pen/Strep. MES-SA cells (RRID:CVCL_1404), a uterine sarcoma cell line, were provided by Dr. Greg Allen (University of California, San Francisco) and were cultured in McCoy’s 5A medium supplemented with 10% FBS and 100 U/mL Pen/Strep. For passaging, these cell lines were incubated with 0.25% trypsin–EDTA containing phenol red (Gibco, 25-200-056) for 5 min at 37 °C. Trypsin was quenched with four volumes of complete medium, and cells were collected by centrifugation at 500 x g (A549 and A204) or 250 x g (MES-SA) for 5 min at room temperature. The supernatant was aspirated, and the cell pellet was resuspended in fresh complete medium.

#### Generation of CD19-overexpressing A549 cells (A549-CD19OE)

A549 cells were plated at 6 x 10^5^ cells per T-25 flask in 4 mL of complete medium. The following day, the medium was replaced with 3 mL of fresh medium, and 1 mL of lentiviral supernatant encoding an SFFV promoter-driven, HA-tagged human CD19 extracellular domain fused to the PDGFR transmembrane domain (Supplementary Table 1) was added together with polybrene (Sigma-Aldrich, TR-1003-G) at a final concentration of 10 µg/mL. Cells were expanded into T-75 flasks, and CD19 expression was assessed 5 days after transduction by flow cytometry using BV650 anti-human CD19 (BioLegend, 302237) and APC anti-HA.11 (BioLegend, 901523). Approximately 75% of cells were CD19-positive before sorting. CD19-positive cells were isolated by fluorescence-activated cell sorting, expanded, and cryopreserved.

#### Generation of HER2-overexpressing A204 cells (A204-HER2OE)

The A204 cells used in this study overexpress human HER2 by CRISPR knock-in of the human HER2 coding sequence into the GAPDH locus, engineered by Dr. Kole Roybal’s laboratory. sgRNAs were designed using the CrispRGold program and purchased from Integrated DNA Technologies (IDT). To produce sgRNA complexes, equal volumes of 100 μM CRISPR-RNA (crRNA) and trans-activating CRISPR RNA (tracrRNA) were mixed, heated at 95 °C for 5 min, and allowed to cool to room temperature. To produce RNP complexes, 100 pmol of Cas12 protein was mixed with 200 pmol gRNA duplex and incubated for 10–20 min at room temperature. A total of 1.0×10^6^ A204 cells were suspended in 20 μL of SF electroporation buffer (Lonza) containing complexed RNPs. After electroporation using program CM-130, the cells were rescued with prewarmed medium. A204 cells were then transduced with rAAV6 donor particles at a multiplicity of infection (MOI) of 1-2×10^5^ genome copies per cell. rAAV6 was removed 24 h later. A204 cells were expanded and assessed for knock-in efficiency by flow cytometry.

#### Generation of mKate2-positive A549, A204, and MES-SA cells

To generate mKate2-positive target cells for IncuCyte assays, the A549-CD19OE, A204-HER2OE, and MES-SA lines described above were each seeded at 5×10^4^ cells per mL in 2 mL of complete medium per well of a 6-well plate. The following day, 60 µL of IncuCyte NucLight Red Lentivirus 2.0 (EF-1α, puromycin; Sartorius, BA-04887) was added directly to each well. Cells were collected 48h later and passaged once, yielding approximately 80% mKate2-positive cells. Cells were then selected and maintained in complete medium containing 8 µg/mL puromycin (InvivoGen, ant-pr-1).

#### SJ-DIPG7 cell culture and derivatives

SJ-DIPG7 cells (SJ-DIPGX7c; RRID:CVCL_C1NH) expressing luciferase and YFP were a gift from Dr. Suzanne Baker (St. Jude Children’s Research Hospital). The SJ-DIPG7 cells were lentivirally transduced with a contruct expressing non-targeting gRNA, puromycin resistance cassette, and mCherry (NT gRNA-EF1a-puro-mCherry; Supplementary Table 1). Cells were then selected and maintained in 8 µg/mL puromycin. SJ-DIPG7 cells were cultured in a 1:1 mixture of Neurobasal medium without phenol red (Gibco, 12348-071) and KnockOut DMEM/F-12 (Gibco, 12660-12). Each liter of basal medium was supplemented with 11 mL each of sodium pyruvate (100x; Gibco, 11360-070), GlutaMAX (100x; Gibco, 35050-061), and MEM non-essential amino acids (MEM NEAA; 100x; Gibco, 11140-050); 10 mL of B-27 supplement without vitamin A (50x; Gibco, 12587-010); 5 mL of N-2 supplement (100x; Gibco, 17502-048); 10 mL of StemPro Neural Supplement (Gibco, A10508-01); 0.5 mL of heparin (0.2% stock solution; STEMCELL Technologies, 07980); and 1 mL of Primocin (50 mg/mL stock solution; InvivoGen, ant-pm-1). Complete medium was further supplemented with animal-free recombinant human EGF (20 ng/mL; PeproTech, AF-100-15-100UG), animal-free recombinant human FGF-basic (FGF-2/bFGF; 20 ng/mL; PeproTech, AF-100-18C-100UG), recombinant human PDGF-AA (10 ng/mL; Gibco, 100-13A-10UG), and recombinant human PDGF-BB (10 ng/mL; Gibco, 100-14B-10UG). SJ-DIPG7 cells were maintained on Geltrex-coated cultureware (Gibco, A4000046802). Geltrex diluted 1:100 in DMEM/F-12 with HEPES (Gibco, 11330032) was applied at 50 µL per well for 96-well plates, 2-3 mL for T-75 flasks, and 5-6 mL for T-175 flasks, and incubated at 37 °C for at least 2 h or overnight. Geltrex was not removed before cell seeding. For passaging, cells were incubated with Accutase (Sigma-Aldrich, SCR005) for approximately 10 min and detached by gentle tapping. Accutase volumes were 2 mL for T-75 flasks and 5 mL for T-175 flasks. Four volumes of Dulbecco’s phosphate-buffered saline (PBS; Corning, MT21031CV) were added, and cells were collected by centrifugation at 300 g for 5 min at room temperature. The supernatant was aspirated, and the cell pellet was resuspended in fresh complete SJ-DIPG7 medium and seeded directly onto Geltrex-coated cultureware.

#### HEK293T cell culture

HEK293T cells (ATCC, CRL-3216; RRID:CVCL_0063) were maintained in DMEM containing L-glutamine and 4.5 g/L glucose without sodium pyruvate (Corning, MT10017CV), supplemented with 10% FBS and 100 U/mL Pen/Strep. For passaging, cells were incubated with 0.05% trypsin–EDTA containing phenol red (Gibco, 25-300-054) for 2-5 min at room temperature. Trypsin was quenched with four volumes of complete medium, and cells were collected by centrifugation at 500g for 5 min at room temperature. The supernatant was aspirated, and the cell pellet was resuspended in fresh complete medium.

#### Cell line maintenance and authentication

Complete media for HEK293T, A549, A204, SJ-DIPG7, and MES-SA cells were passed through a 0.2-µm PES bottle-top filter (Nalgene Rapid-Flow; Fisher Scientific, 09-741-02) and stored at 4 °C. All cell lines were maintained at 37 °C in a humidified atmosphere containing 5% CO₂ and were routinely tested for mycoplasma contamination using the Universal Mycoplasma Detection Kit (ATCC, 30-1012K) or the MycoStrip 2.0 Mycoplasma Detection Kit (InvivoGen, rep-mysncv2-100). Cell line identity was confirmed by short tandem repeat (STR) profiling performed by Labcorp using the PowerPlex 16HS human system. STR profiles were compared against reference profiles in the Cellosaurus database using CLASTR. The parental A549 line,the HER2-overexpressing, mKate2-labeled A204 line, and the mKate2-labeled MES-SA line each showed 100% concordance with their respective reference profiles across 15 markers. SJ-DIPG7-mCherry cell line showed 95.7–97.8% concordance with the SJ-DIPGX7c reference profile. HEK293T cells used for lentiviral production were also profiled, and their STR profiles showed 84.9% concordance with HEK293T reference.

#### Immune cell culture

Human peripheral blood mononuclear cells (PBMCs) were isolated from leukopaks obtained from Vitalant by Ficoll density-gradient centrifugation. Leukopak material was diluted 1:3 in room-temperature PBS containing 2% FBS, and two volumes of diluted blood were layered over one volume of Ficoll-Paque PLUS (Sigma-Aldrich, GE17-1440-02). Samples were centrifuged at 1,100g for 25 min at room temperature with the brake disabled. The PBMC layer was collected by pipetting and transferred to a conical tube. PBMCs were diluted 2:5 with cold PBS containing 2% FBS and centrifuged at 500g for 5 min at 4 °C. The supernatant was aspirated, and cells were subsequently washed twice with 50 mL of cold PBS with 2% FBS by centrifugation at 500g for 5 min at 4°C. Washed PBMCs were resuspended in FBS containing 10% dimethyl sulfoxide (DMSO; Sigma-Aldrich, D2650-100ML) for cryopreservation.

#### Primary human T cells

Total or CD8^+^ T cells were isolated from PBMCs using the EasySep Human T Cell Isolation Kit (STEMCELL Technologies, 17951) or the EasySep Human CD8^+^ T Cell Isolation Kit (STEMCELL Technologies, 17953), respectively, according to the manufacturer’s instructions. Isolated T cells were maintained in complete human T-cell medium (hTCM) consisting of RPMI 1640 containing L-glutamine (Corning, MT10040CV), supplemented with 10% FBS, 1% Pen/Strep, 1% GlutaMAX, 1% sodium pyruvate, 25 mM HEPES buffer (1 M stock solution; Corning, MT25060CI), and 100 IU/mL recombinant human IL-2 (hIL-2; Teceleukin, Hoffmann-La Roche). Cells were plated at 1×10^6^ cells per well in 1 mL in 24-well plates and activated with Dynabeads Human T-Activator CD3/CD28 (Thermo Fisher Scientific, 11131D) at 25 µL per well for 24 h before virus addition and an additional 72h after virus addition.

#### Primary mouse T cells

Spleens were harvested from OT-I mice and processed through a 70-µm cell strainer (CELLTREAT; Fisher Scientific, 50-828-738) in ice-cold PBS-EDTA (Dulbecco’s PBS containing 3.9 mM disodium EDTA dihydrate; Sigma-Aldrich, E5134) using the back of a 1-mL syringe. Cell suspensions were centrifuged at 500g for 5 min at 4 °C, and CD8^+^ T cells were isolated by negative selection using the EasySep Mouse CD8^+^ T Cell Isolation Kit (STEMCELL Technologies, 19853) according to the manufacturer’s instructions. Isolated cells were maintained in complete mouse T-cell medium (mTCM) consisting of RPMI 1640 containing L-glutamine supplemented with 10% FBS, 1% Pen/Strep, 1% GlutaMAX, 1% MEM NEAA, 1% sodium pyruvate, 10 mM HEPES, 50 µM 2-mercaptoethanol (Gibco; Fisher Scientific, 21-985-023), and 100 IU/mL hIL-2. Cells were plated at 1×10^6^ cells per well in 1 mL in 24-well plates and activated with Dynabeads Mouse T-Activator CD3/CD28 (Thermo Fisher Scientific, 11452D) at 25 µL per well for 24 h before virus addition and an additional 72 h after virus addition.

#### Primary human NK cell culture and expansion

Primary human NK cells were isolated from PBMCs using the EasySep Human NK Cell Isolation Kit (STEMCELL Technologies, 17955) according to the manufacturer’s instructions. NK cells were cultured in NK MACS Medium containing NK MACS Supplement (Miltenyi Biotec, 130-114-429), 5% human AB serum (Sigma-Aldrich, SIAL-H4522-100ML), 500 IU/mL hIL-2, and 5 ng/mL recombinant human IL-15 (BioLegend, 570302) (expansion NK MACS medium). For expansion, NK cells were cocultured with 721.221 feeder cells expressing membrane-bound IL-21 (721.221-mbIL21; gift from Dr. Dongfang Liu). Feeder cells were maintained in RPMI 1640 containing L-glutamine, 10% FBS, and 1% Pen/Strep and passaged every 1–3 days. Before coculture, feeder cells were irradiated at 100 Gy and collected. Primary human NK cells and irradiated feeder cells were then seeded in tissue culture flasks at a 1:20 NK cell-to-feeder cell ratio, with initial densities of 2.5×10^5^ NK cells per mL and 5×10^6^ feeder cells per mL in expansion NK MACS Medium. On day 7, an equal volume of fresh expansion NK MACS Medium was added to double the culture volume. Thereafter, fresh medium was added every 2-5 days to maintain NK cell densities of 5-8×10^5^ cells/mL.

### Immune cell viral transduction

#### Primary human T cells

VSV-G pseudotyped lentiviral vectors were produced in HEK293T cells using a second-generation packaging system. HEK293T cells were seeded at 4×10^6^ cells per 10-cm dish (Corning, 08-772-32) 24 h before transfection. Cells were transfected with transfer plasmid (10 µg), psPAX2 packaging plasmid (7.5 µg; Addgene, 12260) and pMD2.G envelope plasmid (2.5 µg; Addgene, 12259) using TransIT-Lenti Transfection Reagent (Mirus Bio, MIR6605) in Opti-MEM (Fisher Scientific, 31985070). Transfection mixtures were incubated for 15 min at room temperature before addition to cells. Viral supernatants were collected 48 h after transfection, passed through a 0.45-µm PES syringe filter (CELLTREAT, CT-229749), and mixed with Lenti-X Concentrator (Takara Bio, 631232) at a 3:1 ratio of viral supernatant to concentrator. After incubation for at least 24 h at 4 °C, samples were centrifuged at 1,500g for 45 min at 4 °C. Concentrated viral pellets were resuspended in Opti-MEM at approximately 1/100 of the original supernatant volume. Primary human CD8^+^ or total T cells were isolated as described above and maintained in complete human T-cell medium supplemented with 100 IU/mL hIL-2. Cells were seeded at 1×10^6^ cells per mL and activated with Dynabeads Human T-Activator CD3/CD28 at a 1:1 bead-to-cell ratio (25 µL Dynabeads per 1×10^6^) for 24 h at 37 °C and 5% CO₂. Activated T cells were transduced with concentrated lentivirus and incubated for 24 h. When T cells were co-transduced with multiple viruses, the CAR expression virus was added first, the IL-2 expression virus was added 6-8 h later, and where applicable, luciferase expression virus was added after a further 16 h. Viral medium was subsequently replaced with fresh complete human T-cell medium containing 100 IU/mL hIL-2, and cells were maintained at approximately 1×10^6^ cells per mL during expansion. CD3/CD28 Dynabeads were magnetically removed 3 days after transduction. Transduction efficiency was assessed by flow cytometry as described below.

#### Primary mouse T cells

Ecotropic murine retroviral vectors were produced in HEK293T cells seeded at 7.5×10^5^ cells per well of a 6-well plate in 2.5 mL of medium. The following day, cells were transfected with 1,500 ng of transfer plasmid and 1,500 ng of pCL-Eco (Addgene Plasmid #12371) packaging plasmid using FuGENE 4K (Promega, E5911) in Opti-MEM, with complexes incubated for 30 min at room temperature before dropwise addition of 250 µL per well. Sixteen hours after transfection, medium was replaced with complete mouse T-cell medium. Non-tissue-culture-treated 12-well plates were coated overnight at 4 °C with 500 µL per well of 50 µg/mL RetroNectin Recombinant Human Fibronectin Fragment (RetroNectin; Takara Bio, T100B) in sterile PBS, then blocked with 500 µL of PBS containing 2% FBS for 1 h at room temperature before use. Viral supernatants were collected, centrifuged at 500g for 5 min, passed through a 0.22-µm PVDF syringe filter (Millipore Sigma, SLGVR33RS), and added at 2 mL per coated well. Activated OT-I T cells were collected together with beads, centrifuged at 500g for 5 min, resuspended at 1-3×10^6^ cells per mL, and added at 1 mL per well. Plates were centrifuged at 2,000g for 1 h at 23 °C and incubated overnight at 37 °C. The following day, cells were collected, centrifuged at 500g for 5 min, resuspended in 3 mL of complete mouse T-cell medium and replated into fresh tissue-culture-treated 12-well plates. Transduction efficiency was assessed by flow cytometry at least 2 days after the medium change.

#### Primary human NK cells

VSV-G-pseudotyped lentiviral vectors were produced and concentrated as described above. Following 3 weeks of expansion as described above, primary human NK cells were restimulated with 100-Gy-irradiated 721.221-mbIL21 feeder cells at a 1:20 NK cell-to-feeder cell ratio. Three days after restimulation, NK cells were transduced by RetroNectin-assisted spinoculation. Non-tissue-culture-treated 24-well plates were coated with 0.5 mL of 25 µg/mL RetroNectin in sterile PBS for 2 h at room temperature or overnight at 4 °C. Wells were blocked with 0.5 mL of 2% FBS in PBS for 30 min at room temperature and washed once with 1 mL of PBS. Concentrated lentivirus diluted in 0.5 mL of expansion NK MACS Medium was added to each well, and plates were centrifuged at 2,000g for 1 h at 32 °C. NK cells were then added at 5×10^5^ NK cells per well in an additional 0.5 mL of expansion NK MACS Medium, and plates were centrifuged at 1,000g for 10 min at 32 °C. Cells were incubated overnight at 37 °C and 5% CO₂. The following day, viral medium was replaced with fresh expansion NK MACS Medium, and cells were maintained until assessment of transduction efficiency by flow cytometry 5 days after virus addition.

#### In vitro irradiation

Cells were irradiated using either a small-animal radiation research platform (SARRP; Xstrahl) or an X-RAD 320 (Precision X-Ray). The SARRP was operated at 220 kV and 13 mA with 0.25 mm Cu filtration, with the beam head at home position (0°) and an open field. Flasks and plates were positioned on the treatment platform with the acrylic plate in place, corresponding to a dose rate of 1.27 Gy min⁻¹ at approximately 1 cm medium depth as determined by institutional dosimetry. The X-RAD 320 was operated at 320 kV and 12.5 mA with a 2 mm Al filter at a source-to-surface distance of 60 cm, corresponding to a dose rate of approximately 1.7 Gy min⁻¹. The indicated doses were delivered by timed exposure on the SARRP and by the integrated dose monitor on the X-RAD 320. For coculture experiments, irradiation was performed at the specified time after coculture establishment.

#### Flow cytometry

Flow cytometry data were acquired using a 3-laser Cytek Aurora Northern Lights or a 5-laser Cytek Aurora (UCSF Parnassus Flow Cytometry Core). Cells were gated by forward and side scatter (FSC/SSC), followed by singlet gating using FSC-A versus FSC-H, and live cells were identified by staining with Zombie NIR or Zombie UV viability dye. In vitro cultures consisted of purified CD8^+^ T cells and were not stained for lineage markers except where specified. Tumor-infiltrating human T cells were identified as CD45^+^CD8^+^, and RADACL-T cells were identified by expression of the constitutive mCitrine transduction reporter. Representative gating strategies are shown in **Supplementary Fig. 1.** Data were analyzed using CellEngine (CellCarta; RRID:SCR_022484), except that FCS files from fixed tumor samples were first pre-gated in FlowJo v10.10.1 (BD Biosciences) through scatter, singlet, viability and CD45 gates, and the CD45^+^ population was exported for subsequent analysis in CellEngine.

#### In Vitro Flow cytometry staining

Cells were transferred to 96-well V-bottom plates (Greiner Bio-One; Fisher Scientific, 07-000-157), collected by centrifugation at 500g for 5 min at 4 °C and washed once with 200 µL of cold PBS-EDTA (Dulbecco’s PBS containing 3.9 mM disodium EDTA dihydrate; Sigma-Aldrich, E5134). Cell pellets were resuspended in 40 µL of PBS-EDTA containing the appropriate extracellular staining antibodies and Zombie NIR viability dye (1:200) and incubated for 15 min at room temperature or 30 min on ice, protected from light. Antibody identities, clones, catalogue numbers and working dilutions are provided in Supplementary Table 2. Following staining, 200 µL of PBS-EDTA-BSA (PBS-EDTA supplemented with 0.5% (wt/vol) BSA; Sigma-Aldrich, A7030) was added to each well, and cells were collected by centrifugation at 500g for 5 min at 4 °C. Cells were resuspended in 100 µL of PBS-EDTA-BSA for acquisition on a 3-laser Cytek Aurora Northern Lights spectral flow cytometer. Samples were mixed immediately before acquisition and every 12 wells during plate acquisition to minimize cell settling.

#### Intracellular Ki-67 staining

Intracellular Ki-67 staining was performed using the eBioscience Foxp3/Transcription Factor Staining Buffer Set (Invitrogen, 00-5523-00) with modifications to the manufacturer’s protocol. Cells were collected from culture, washed with cold PBS-EDTA and stained with Zombie NIR viability dye (1:200 in PBS-EDTA) for 30 min on ice protected from light. Staining was quenched by adding PBS-EDTA-BSA, and an aliquot of each sample was collected for intracellular staining. Cells were resuspended in 200 µL of fixation/permeabilization working solution and incubated overnight at 4 °C protected from light. Following fixation, cells were washed once with PBS-EDTA-BSA and stored in 250 µL of PBS-EDTA-BSA at 4 °C for approximately 1 week, protected from light. Before antibody staining, cells were washed once with PBS-EDTA and twice with 1x Permeabilization Buffer. Cells were then incubated with PE/Cyanine7-conjugated anti-human Ki-67 antibody (1:100 in 1x Permeabilization Buffer) for 45 min at room temperature, protected from light. Following two washes with 1x Permeabilization Buffer, cells were resuspended in 100 µL of PBS-EDTA-BSA for acquisition on a 3-laser Cytek Aurora Northern Lights spectral flow cytometer. Centrifugation steps were performed at 500g for 5 min at 4 °C before permeabilization-buffer washes and at room temperature thereafter.

#### Intracellular IL-2 staining

Intracellular IL-2 staining was performed using the BD Cytofix/Cytoperm Fixation/Permeabilization Solution Kit with BD GolgiStop (BD Biosciences, BDB554715) according to the manufacturer’s instructions with modifications described below. RADACL→sIL-2 CD8^+^ T cells were incubated with GolgiStop (1 µL per mL of medium) for the final 6 h before collection at 24 or 48 h. Cells were collected in 96-well V-bottom plates, washed with 200 µL of PBS-EDTA and stained with Zombie NIR viability dye for 30 min on ice protected from light. Staining was quenched with PBS-EDTA-BSA, and cells were washed once with 250 µL of PBS-EDTA-BSA. Cells were then resuspended in 100 µL of BD Cytofix/Cytoperm solution and incubated for 20 min on ice. Following fixation, cells were washed twice with 250 µL of 1x BD Perm/Wash buffer and resuspended in 50 µL of 1x BD Perm/Wash buffer containing APC-R700 rat anti-human IL-2. Cells were incubated for 30 min on ice protected from light, washed twice with 250 µL of 1x BD Perm/Wash buffer and resuspended in 60 µL of PBS-EDTA-BSA for acquisition on a 3-laser Cytek Aurora Northern Lights spectral flow cytometer.

#### Flow cytometry of tumor-infiltrating T cells

Dissociated tumor cells, prepared as described in the corresponding tumor model sections, were resuspended in 500 µL of 1:200 Zombie UV in PBS-EDTA and incubated for 20 min on ice protected from light. Staining was quenched with 10 mL of PBS-EDTA-BSA, and cells were collected by centrifugation at 500g for 5 min at 4 °C. Cells were resuspended in 1 mL of PBS-EDTA-BSA and fixed by addition of 100 µL of 16% paraformaldehyde (Thermo Fisher Scientific, 28908) for 10 min at room temperature, giving a final concentration of approximately 1.5%. Fixed cells were centrifuged at 600g for 5 min at 4 °C, resuspended in PBS-EDTA-BSA and distributed as 1-mL aliquots across 96-well cluster tubes (Corning; Fisher Scientific, 07-200-322). Aliquots were washed twice in 1 mL of PBS-EDTA-BSA, centrifuged at 600g for 5 min at 4 °C and stored at -80 °C until staining.

Aliquots were thawed at room temperature immediately before staining. All staining was performed using the eBioscience Foxp3/Transcription Factor Staining Buffer Set (Invitrogen, 00-5523-00) with modifications to the manufacturer’s protocol. Cells were transferred to 96-well V-bottom plates and collected by centrifugation at 500g for 5 min at 4 °C, then incubated with 10 µL of Human TruStain FcX Fc receptor blocking solution (BioLegend, 422302) diluted 1:50 in PBS-EDTA-BSA for 10 min on ice. Without an intervening wash, 40 µL of surface antibody master mix prepared in PBS-EDTA-BSA was added directly, and samples were incubated for 20 min on ice protected from light. Samples were brought to 200 µL with PBS-EDTA-BSA and washed once with 200 µL of PBS-EDTA-BSA. Cells were resuspended in 200 µL of fixation/permeabilization working solution and incubated overnight at 4 °C protected from light. All subsequent centrifugation steps were performed at 600g for 5 min at 4 °C. Cells were washed once with 200 µL of 1x Permeabilization Buffer, resuspended in 200 µL of 1x Permeabilization Buffer and incubated for 30 min on ice. Cells were then incubated with 50 µL of intracellular antibody master mix prepared in 1x Permeabilization Buffer for 30 min on ice protected from light, brought to 200 µL with 1x Permeabilization Buffer, washed once with 200 µL of PBS-EDTA-BSA and resuspended in PBS-EDTA-BSA for acquisition on a 5-laser Cytek Aurora. The panel comprised Zombie UV viability dye, CD45, CD3, CD8, myc tag, Ki-67, CD45RA, CD45RO, CCR7, CD27, CD25, Bcl-2, PD-1 and TIM-3, with mCitrine, EGFP, tagBFP and miRFP670nano3 fluorescence used to identify transduced populations. Spectral unmixing reference controls comprised single-stained primary human CD8^+^ T cells expressing each fluorescent reporter, as well as cells stained with the viability dye, and UltraComp eBeads Compensation Beads for all antibody-conjugated fluorophores. All antibodies were used at a 1:100 dilution, with the exception of the anti-Myc tag antibody, which was used at 1:25, and APC-R700 anti-human IL-2, which was used at 1:50. Antibody identities, clones and catalogue numbers are provided in Supplementary Table 2.

#### T-cell survival and proliferation assays

T-cell survival was assessed by flow cytometry using Zombie NIR viability dye. Live-cell concentrations were determined by volumetric counting on the flow cytometer. Total live-cell numbers per well were calculated by back-calculating from the measured cell concentration and the corresponding culture volume. For 96-well assays, cells were seeded at 5×10^5^ cells per mL in 100-200 µL per well. Each time point was collected from a separate well, and the entire well was harvested for analysis. For assays performed in 24- or 6-well plates, cells were seeded at 5×10^5^ to 1×10^6^ cells per mL in 1-3 mL of medium. At each time point, half of the culture volume was collected for analysis, and the well was replenished with fresh medium. Where indicated, culture medium was supplemented with recombinant human IL-2 (100 IU/mL unless otherwise specified), IL-7 (80 ng/mL; BioLegend, 581902), IL-12 (p70) (10 ng/mL; BioLegend, 573002), IL-15 (50 ng/mL; BioLegend, 570302) or IL-18 (50 ng/mL; BioLegend, 592102), individually or in the indicated combinations. For the IL-2 titration, cells were cultured across a range of 1 to 10,000 IU/mL alongside a no-cytokine control. Abundance for both the titration and the cytokine combination experiments was assessed 48 h after irradiation.

#### CellTrace proliferation assays

Human CD8^+^ T cells were labeled with CellTrace Violet (CellTrace Violet Cell Proliferation Kit; Invitrogen, C34571) at 1:1,000 from a 5 mM DMSO stock (5 µM final) in PBS at 1 x 10^6^ cells per mL for 20 min at 37 °C protected from light. Labeling was quenched with an equal volume of complete human T-cell medium for 5 min at 37 °C, and cells were washed and resuspended in complete human T-cell medium with or without 100 IU/mL hIL-2. Cells were seeded at 5×10^5^ cells per well in 500 µL in 24-well plates, rested for 1 h, and irradiated at 0, 2, or 4 Gy as described in the In vitro irradiation section. At 24, 72, and 120 h after irradiation, cells were harvested and stained with Zombie NIR (1:200) and PE anti-human CD8 (BioLegend, 344706; 1:100), and CellTrace Violet dilution was assessed by flow cytometry.

#### In vitro RADACL induction assays

Cells were activated and transduced with the indicated vectors as described above. Unless otherwise specified, experiments in this section used primary human CD8^+^ T cells. Cells were exposed to the indicated radiation doses as described in the In vitro irradiation section, and cargo expression and cell counts were assessed by flow cytometry at the specified time points after irradiation.

#### BFP induction kinetics

Seven days after transduction, RADACL→BFP T cells were seeded in 24-well tissue culture plates at 1×10^6^ cells per well in 1 mL of complete human T-cell medium supplemented with 100 IU/mL hIL-2 and irradiated at indicated doses. BFP expression was assessed by flow cytometry on days 1, 2, 4, 8, 12, and 13 after irradiation. At each time point, one-quarter of the culture volume was collected and replaced with an equal volume of fresh supplemented medium. To assess reinduction, remaining cells from the initial 2-Gy condition were irradiated again on day 13 at 0, 2, 4, and 8 Gy. BFP expression was subsequently assessed on days 1, 2, 4, and 6 after reirradiation.

#### IL-2 induction

Seven days after transduction, RADACL→sIL-2 CD8^+^ T cells were seeded in 96-well tissue culture plates at 5×10^⁴^ cells per well in 100 µL of unsupplemented hTCM and irradiated at 0, 2, 4, and 8 Gy. Culture supernatants were collected 1 day after irradiation for quantification of secreted IL-2 by ELISA, as described below. Separate wells were harvested in their entirety on days 1, 2, 3, 5, and 7 after irradiation for flow cytometric cell counting. Wells designated for harvest on days 5 and 7 received an additional 100 µL of fresh medium without supplemental hIL-2 on day 3.

#### CAR induction kinetics

Eight days after transduction, RADACL→CAR CD8^+^ T cells were seeded in 24-well tissue culture plates at 1×10^6^ cells per well in 1 mL of complete human T-cell medium supplemented with 100 IU/mL hIL-2. Cells were subsequently irradiated at the indicated doses, and CAR surface expression was quantified by flow cytometry using 1:100 AF647-conjugated anti-Myc tag antibody on days 1, 2, 3, 5, 6, and 7 after irradiation. At each time point, one-quarter of the culture volume was collected and replaced with an equal volume of fresh supplemented medium.

#### CAR and IL-2 induction kinetics

Seven days after transduction, CD8^+^ T cells co-transduced with RADACL→CAR and RADACL→sIL-2 vectors (RADACL→CAR/sIL-2 T cells) were seeded in 96-well tissue culture plates at 5×10^4^ cells per well in 100 µL of complete human T-cell medium without supplemental hIL-2 and irradiated. Separate wells were harvested in their entirety on days 1, 2, 3, 5, and 7 after irradiation for flow cytometric quantification of CAR surface expression and cell counts. Wells designated for harvest on days 5 and 7 received an additional 100 µL of fresh medium without supplemental IL-2 on day 3. Supernatants were collected on day 1 for IL-2 ELISA, and half of the cells from the day 7 time point were fixed for subsequent intracellular Ki-67 staining.

#### Primary human NK cell BFP induction

Five days after transduction, RADACL→BFP NK cells were seeded at 5×10^5^ NK cells per mL in 3 mL of expansion NK MACS Medium in 6-well tissue culture plates, with each irradiation condition assigned to a separate plate. Cells were irradiated at 0, 2, 5, or 10 Gy. BFP expression was assessed by flow cytometry 24 h after irradiation.

#### RADACL induction in mouse CD8^+^ T cells

Mouse splenic CD8^+^ T cells were isolated from OT-I mice, activated and retrovirally transduced with the p53RE-Fx8→BFP reporter or its scrambled counterpart as described above, alongside a vehicle-transduced control. CD3/CD28 Dynabeads were removed 3 days after transduction. Four days after transduction, cells were seeded at 1×10^6^ cells per mL in 1 mL per well of 12-well plates and irradiated at 0, 1, 2, 5, or 10 Gy as described in the In vitro irradiation section.

#### JAK inhibition

Human CD8^+^ T cells were cultured in complete human T-cell medium with or without 100 IU/mL hIL-2. Cells were cultured in the presence of tofacitinib (MedChemExpress, HY-40354) at 100 nM, 1 µM, or 10 µM, with DMSO-treated cells included as a vehicle control. Cells were seeded at 5×10^5^ cells per well in 500 µL of medium in 24-well plates. Approximately 1 h after addition of tofacitinib, cells were exposed to 0, 2, or 4 Gy. Cells were collected 48 h after irradiation and analyzed by flow cytometry.

#### Nutlin and cisplatin treatment

Human CD8^+^ T cells transduced with the p53RE-Fx8→BFP reporter, for nutlin experiments, or with RADACL→CD19 CAR(v1), which carries a bicistronic BFP reporter, for cisplatin experiments, were collected, counted, resuspended at 1×10^6^ cells per mL and plated at 5×10^5^ cells per well in 500 µL in 24-well plates. For p53 activation, nutlin-3 (MedChemExpress, HY-50696) was added from a 10 mM stock in DMSO to a final concentration of 10 µM. Plates were mixed gently and returned to the incubator for 1 h at 37 °C, and cells were then irradiated at the indicated doses as described in the In vitro irradiation section. For cisplatin treatment, a 50 mM stock of cisplatin (Sigma-Aldrich, P4394) in DMSO was diluted to 100x intermediate stocks and added at 5 µL per well, giving final concentrations of 0.3, 1, 3, 10, or 30 µM. Cisplatin-treated cultures were not irradiated. Vehicle wells in both arms received an equivalent volume of DMSO. BFP expression was assessed by flow cytometry 24 h after irradiation or 24 h after cisplatin addition.

#### IL-2 ELISA

Cytokine concentrations in cell-culture supernatants were quantified by enzyme-linked immunosorbent assay (ELISA). At the indicated experimental time points, cell suspensions were centrifuged at 500g for 5 min at 4 °C, and clarified supernatants were collected, snap-frozen, and stored at −80 °C until analysis. IL-2 concentrations were measured using either the Human IL-2 Quantikine QuicKit ELISA (R&D Systems, QK202) or the Human IL-2 Quantikine ELISA Kit (R&D Systems, D2050), as indicated. Culture supernatants were diluted 1:5 before analysis. ELISAs were performed according to the manufacturer’s instructions. Absorbance was read at 450 nm on a BioTek Synergy 2 microplate reader using Gen5 v2.09.1, and cytokine concentrations were determined from the corresponding standard curves.

#### IncuCyte cytotoxicity assays

In vitro CAR T-cell cytotoxicity was assessed by longitudinal live-cell imaging using IncuCyte SX3 or SX5 systems (Sartorius). A204, A549, and MES-SA target cells were transduced with NucLight Red lentivirus to express nuclear-localized mKate2. SJ-DIPG7 or MES-SA cells endogenously expressing B7-H3, A549-CD19OE, or A204-HER2OE cells were seeded at 1×10^4^ per well in 96-well plates. SJ-DIPG7 cells were seeded in Geltrex-coated plates in complete SJ-DIPG7 medium, whereas A204, A549, and MES-SA cells were seeded in human T-cell medium without supplemental IL-2. Target cells were allowed to adhere for 4-6 h at 37 °C before the addition of effector T cells.

Five days after lentivirus transduction, T cells were collected by centrifugation, resuspended in the corresponding IL-2-free assay medium, and incubated for 2-3 h to remove residual IL-2 from routine culture. CAR-effector cells were defined as cells carrying the RADACL-CAR transgene, identified by mCitrine transduction-reporter positivity, or constitutive CAR-T cells, identified by BFP positivity or surface staining for the CAR-associated FLAG or myc tag. CAR-effector-cell input was normalized by flow cytometry using these construct-specific markers. Each well received a T-cell input containing 1×10^4^ CAR marker-positive CAR-effector cells, corresponding to a CAR-effector-to-target ratio of 1:1. RADACL-CAR-T-cell input was therefore normalized on the basis of transduction rather than CAR expression before irradiation. Control T cells were seeded at the mean total T-cell number per well across the corresponding experimental conditions, including both marker-positive and marker-negative cells. For mixed conditions assessing inducible sIL-2 support *in trans*, 1×10^4^ mCitrine-positive RADACL-CAR-T cells and 1×10^4^ mCitrine- or GFP-positive RADACL→sIL2 T cells were added sequentially. RADACL→sIL2 T cells were considered a separate support population and were not included in the CAR-effector-to-target ratio calculation. Where indicated, recombinant human IL-2 was added to a final concentration of 100 IU/mL. Thirty minutes after seeding was complete, cocultures were exposed to the indicated radiation doses as described in the In vitro irradiation section. Co-cultures were maintained at 37 °C and 5% CO₂ and imaged every 4 h for 5-7 days. Tumor growth was quantified longitudinally as integrated red intensity on the IncuCyte SX3 or integrated orange intensity on the IncuCyte SX5. Tumor-only wells and wells containing tumor cells co-cultured with untransduced control T cells were included as negative controls.

#### Tumor rechallenge assays

Three days after initiation of the primary co-culture, recovered cells were transferred to freshly seeded tumor cells for rechallenge. HER2-overexpressing, mKate2-expressing A204 target cells were seeded at 1×10^4^ cells per well in 100 µL of complete human T-cell medium without supplemental IL-2 and allowed to adhere for 5-6 h at 37 °C. The entire culture volume from each primary co-culture well was transferred to a 96-well V-bottom plate and centrifuged at 500g for 5 min at 4 °C. Supernatants were discarded, and cell pellets were resuspended in 100 µL of fresh complete human T-cell medium without supplemental IL-2. The entire recovered cell suspension was transferred to the corresponding well containing freshly adhered target cells, without renormalizing T-cell input or resetting the effector-to-target ratio. After 1 h, rechallenge co-cultures were exposed to the indicated radiation doses to reinduce the RADACL circuit. Rechallenge cultures were monitored by IncuCyte live-cell imaging as described above.

### Bulk RNA sequencing and analysis

#### Bulk-RNA sample preparation

Human CD8^+^ T cells from three independent donors were used for bulk RNA sequencing. For each donor, cells were seeded at 1.25×10^6^ cells per mL in 4 mL per well of 6-well plates, corresponding to 5×10^6^ cells per sample, in complete human T-cell medium containing no cytokine, 100 IU/mL hIL-2, or 50 ng/mL IL-15. Cells were seeded in the assigned medium 12 to 24 h before irradiation. Plates were irradiated at 0 or 2 Gy as described in the In vitro irradiation section, giving 18 samples in total across three donors, three cytokine conditions, and two radiation doses. Two hours after irradiation, cells were collected, centrifuged, and resuspended in 50 µL of DNA/RNA Shield (Zymo Research, R1100-50). Samples were submitted to Plasmidsaurus for library preparation and sequencing.

#### RNA-seq quantification and differential expression

Raw reads were pseudoaligned to the human reference transcriptome (GRCh38, Ensembl release 109) using kallisto (v0.50.1). Transcript-level abundances were imported and summarized to gene level using tximport (v1.38.2). Differential expression was performed with DESeq2 (v1.50.2), modeling donor as a blocking covariate (design: ∼ donor + group). Genes with fewer than 10 counts in at least 3 samples were excluded prior to fitting. Pairwise contrasts were tested using the Wald test with Benjamini–Hochberg correction; genes with |log2 fold change| > 1 and FDR < 0.05 were considered differentially expressed. For PCA visualization, donor effects were removed from variance-stabilized counts using limma’s (v3.66.0) removeBatchEffect.

#### Gene set enrichment analysis

Pre-ranked GSEA was performed with clusterProfiler (v4.18.4) using genes ranked by sign(log2FC) x −log10(*P*). Hallmark gene sets (v2025.1.Hs) were obtained from MSigDB (v25.1.1). Gene sets with FDR < 0.25 were considered enriched.

#### Transcription factor activity

TF activity was inferred from DESeq2 contrast statistics using the univariate linear model (ULM) in decoupleR (v2.9.7), with the CollecTRI regulon (minimum 10 targets per TF).

#### T cell state scoring

Single-sample GSEA scores were computed with GSVA (v2.4.9) ssGSEA method, normalized) on variance-stabilized counts collapsed to HGNC symbols. Gene signatures for exhausted, memory, effector, tissue-resident memory, naive, proliferating, and senescent T cell states were derived from Sade-Feldman et al.^23^ and Zheng et al.^24^ (Supplementary Table 3). The proliferation and IL-2 response signatures were derived from MSigDB Hallmark gene sets. Differences across conditions were assessed by two-way ANOVA (radiation x cytokine) with Benjamini–Hochberg correction.

#### Software

All analyses were performed in R (v4.5).

#### Mouse models

All animal procedures were performed in accordance with protocols approved by the UCSF Institutional Animal Care and Use Committee. NOD.Cg-*Prkdc^scid^ Il2rg^tm1Wjl^*/SzJ (NSG; RRID:IMSR_JAX:005557) mice were purchased from The Jackson Laboratory and bred by the UCSF Laboratory Animal Resource Center Breeding Core. OT-I TCR transgenic mice (C57BL/6-Tg(TcraTcrb)1100Mjb/J; RRID:IMSR_JAX:003831) were provided by the laboratory of Dr. Matthew Spitzer (University of California, San Francisco). Mice were 7-12 weeks old at study enrollment. Female mice were used for the A549-CD19OE experiments, and both male and female mice were used for the A204-HER2OE experiments. Animals were housed under standard specific pathogen-free barrier conditions with ad libitum access to food and water on a 12-h light/dark cycle. Sample sizes for animal experiments were selected on the basis of prior experience with the corresponding tumor models and the expected magnitude of treatment effects. Unless otherwise specified, animals were randomized to experimental groups with stratification by baseline tumor volume. Littermates were distributed across experimental groups where feasible. Investigators were not blinded to group allocation, because delivering tumor-directed radiation and the identity of the administered cell product made the assignment apparent at the time of treatment. Tumor measurements and bioluminescence images were recorded against animal identifiers, with group assignments hidden during data collection and applied at the time of analysis. Unless otherwise specified, T-cell doses are reported as the number of transduced cells, quantified by flow cytometry using construct-specific markers as described above, and control animals received matched total T-cell numbers. Animals were eligible for randomization if tumors were successfully engrafted and tumor volume was between approximately 60 and 365 mm³. Animals were excluded from enrollment or analysis for tumor engraftment failure, tumor volume outside the enrollment target range, or technical failure of the assigned intervention. In the A549-CD19OE model, one animal in the RADACL→CD19 CAR 4 Gy group was identified as a significant outlier by Grubbs’ test (two-sided, α = 0.05) applied once to normalized tumor volume at endpoint across all animals in that group, and was excluded from the analysis. Animals were euthanized when they reached the planned experimental endpoint or humane endpoints, which included at least 15% loss of body weight, body condition score of 2 or less, neurologic impairment, or any clinical condition judged by veterinary staff to require euthanasia. For tumor-bearing animals, additional humane endpoints included tumor length exceeding 2 cm, persistent tumor ulceration, bleeding, impaired mobility, or distress.

In the A204-HER2OE systemic T-cell delivery experiment, 31 animals were enrolled (control T + radiation, n = 5; constitutive CAR + radiation, n = 7; RADACL + radiation, n = 11; RADACL without radiation, n = 8). Two animals in the constitutive CAR group reached the weight-loss humane endpoint before the first scheduled radiation dose and were therefore never randomized to an irradiated laterality. These animals are included in the body-weight and lung histopathology analyses and excluded from the paired bioluminescence and tumor-volume analyses, which require both an irradiated and a contralateral unirradiated tumor in the same animal. Lungs were analyzed for 24 of 31 animals (control T, n = 4; constitutive CAR, n = 6; RADACL without radiation, n = 5; RADACL + radiation, n = 9). The remaining 7 animals were found dead outside of working hours, and by the time of recovery the lung tissue was too stiff to inflate and was not embedded.

#### A549-CD19OE tumor model

CD19-overexpressing A549 tumor cells were used to establish single-flank tumor models in female NSG mice. Tumor cells suspended in 100 µL of PBS were implanted subcutaneously into one flank at 5×10^5^ cells per mouse in the first cohort and 1×10^6^ cells per mouse in the second. Tumors were allowed to grow for 28 and 31 days respectively, at which point mice were randomized to treatment groups with stratification by baseline tumor volume. Treatment groups were 0 Gy with control T cells, 0 Gy with transduced T cells, 4 Gy with control T cells, and 4 Gy with transduced T cells. Transduced T cells were administered by local peritumoral injection at 2.5×10^5^ or 1×10^6^ cells per mouse as indicated, with control animals receiving matched total T-cell numbers. Tumors were irradiated as described in the In vivo irradiation section, delivered as a single 4-Gy dose 24 h after T-cell injection. Tumor growth was monitored every 2–3 days by caliper measurements, and tumor volume was calculated as V = (L x W^2^)/2, where L and W represent tumor length and width, respectively. Animals were followed to humane endpoint as defined in the Mouse models section, and tumors were not harvested for downstream analysis. Data from the two experiments were pooled, with tumor volumes normalized to the volume on the day of irradiation.

#### A204-HER2OE bilateral tumor model

HER2-overexpressing A204 tumor cells were used to establish bilateral tumor models in NSG mice. A total of 2×10^6^ tumor cells suspended in 100 µL of basal McCoy’s 5A medium were implanted subcutaneously into each flank. Tumors were allowed to grow for approximately 21 days before T-cell administration, when tumors typically reached 5-9 mm in length. T cells co-transduced with RADACL→HER2 CAR and RADACL→sIL-2, and additionally transduced with Luciferase-GFP, were administered by local peritumoral injection adjacent to each tumor. A total of 1×10^7^ transduced T cells were administered per tumor. Two independent experiments were performed, using RADACL→sIL-2(v3) in the first and RADACL→sIL-2(v1) in the second, and the data were pooled. The right flank tumor was irradiated in all animals as described in the In vivo irradiation section. Irradiation was administered as three 4-Gy fractions, with 1 week between fractions. The first radiation fraction was administered 24 h after T-cell injection. Tumor growth was monitored every 2–3 days by caliper measurements, and tumor volume was calculated as above. T-cell localization and persistence were monitored by bioluminescence imaging as described in the Bioluminescence imaging section. Tumors were harvested on day 20, and both tumors from each animal were processed individually. Tumors were weighed and minced in 20-mL scintillation vials (Fisherbrand; Fisher Scientific, 03-337-23A), then digested in RPMI 1640 containing collagenase IV (4 mg/mL; Worthington Biochemical, LS004189) and DNase I (0.1 mg/mL; Sigma-Aldrich, DN25) with stirring for 30 min at 37 °C. The digest was mashed through a 70-µm cell strainer using the back of a 1-mL syringe, and the filtrate was passed through a second 70-µm strainer with PBS-EDTA washes. Cells were centrifuged at 500g for 5 min at 4 °C, and the resulting suspension was processed for flow cytometry.

#### A204-HER2OE bilateral tumor model with systemic T-cell delivery

A204-HER2OE tumor cells were used to establish bilateral tumor models in NSG mice. A total of 2.5×10⁶ tumor cells suspended in 100 µL of basal McCoy’s 5A medium were implanted subcutaneously into each flank, and tumors were allowed to grow for 19 days before T-cell administration. T-cell products comprised control T cells, T cells transduced with a constitutive HER2 DARPin CAR, and T cells co-transduced with RADACL→HER2 CAR and RADACL→sIL-2(v5), with all three products additionally transduced with an effLuc reporter lentivirus. T cells were administered on day 0 as a single retro-orbital injection of 100 µL under isoflurane anesthesia. The constitutive CAR and RADACL groups each received 1×10⁷ transduced T cells per mouse, quantified by flow cytometry as FLAG-tag-positive cells for the constitutive CAR product and as YFP-positive cells for the RADACL→HER2 CAR circuit. Control animals received matched total T-cell numbers, approximately 1.4×10⁷ cells per mouse. Animals assigned to radiation received 4 Gy to one flank tumor as described in the In vivo irradiation section, delivered on days 6, 13, and 20, with the irradiated laterality assigned at random for each mouse and the contralateral tumor left unirradiated as a within-animal control.

Body weight, caliper tumor measurements and bioluminescence imaging were performed every 1-4 days through day 23 after T-cell injection. Tumor volume was calculated as above. T-cell localization and persistence were monitored by bioluminescence imaging as described in the Bioluminescence imaging section, with total flux quantified in separate regions of interest drawn over each flank tumor. Body weights were normalized to the weight recorded immediately before T-cell injection on day 0, and loss of 15% or more relative to that baseline was treated as a humane endpoint as defined in the Mouse models section.

#### Lung tissue collection and processing

At the time of euthanasia, lungs were collected into 50 mL conical tubes containing PBS and inflated with approximately 1 mL of a 1:1 mixture of 30% sucrose (w/v) and OCT compound. Tissue was transferred to 4% paraformaldehyde, prepared by passing a 16% ampule (Thermo Fisher Scientific, 28908) through a 0.1 µm PVDF syringe filter (Millipore, SLVVR33RS) and diluting one part in three with PBS, and fixed overnight at 4 °C with the tissue fully submerged in solution. The following day, fixative was replaced with PBS for 5 min and then with 30% sucrose (w/v) in PBS (Sigma-Aldrich, S0389), and tissue was cryoprotected overnight at 4 °C. Excess sucrose was blotted from the tissue, which was placed on a thin layer of OCT in a cryomold, partially frozen in a dry ice and ethanol slurry, then fully covered with OCT, frozen completely and stored at -80 °C. Lungs were sectioned at 5 µm using a Leica CM3050S cryostat and sections were mounted on Premium Superfrost microscope slides (Fisher Scientific, 125443). Slides were stored at -80 °C until staining.

#### A204-HER2OE single-flank tumor model

A204-HER2OE tumor cells were used to establish single-flank tumors in NSG mice. A total of 2.5×10^6^ tumor cells suspended in 100 µL of basal McCoy’s 5A medium were implanted subcutaneously into one flank and allowed to grow for 35 days. T cells co-transduced with RADACL→HER2 CAR and RADACL→sIL-2(v5) were administered by local peritumoral injection at 8×10^6^ transduced cells per mouse. All animals received 4 Gy to the tumor 24 h after T-cell injection, as described in the In vivo irradiation section, then animals were randomly assigned to receive a second dose of either 0 or 4 Gy on day 5. Tumors were harvested 2 days after the second dose, dissociated, and analyzed as described in the Flow cytometry of tumor-infiltrating T cells section. Circuit output was quantified as the frequency of tagBFP-positive and miRFP670nano3-positive cells among co-transduced RADACL-T cells, reporting the HER2 CAR and sIL-2 circuits respectively.

### In vivo irradiation

#### Subcutaneous tumor models

Mice were anesthetized in an induction chamber and maintained under 2.5% isoflurane in oxygen delivered through a nose cone while positioned on the SARRP treatment stage. Cone-beam CT images were acquired for each animal and used for treatment planning in MuriPlan (v3.0.2; Xstrahl). The isocenter was positioned at the center of the target tumor, and dose was prescribed to the isocenter. Delivery time was calculated individually for each animal on the basis of the planned geometry. Subcutaneous tumors were irradiated using a 1 x 1 cm collimator, with the radiation field defined at isocenter and delivered as a single 180° arc from −90° to +90°. Radiation doses and schedules for each model are described in the corresponding model sections.

#### Bioluminescence imaging

Bioluminescence imaging was performed using a Spectral Advanced Molecular Imager (AMI; Spectral Instruments Imaging) with Aura v4.5.3 acquisition software. D-luciferin (30 mg/mL in PBS; Gold Biotechnology, Fisher Scientific 50-153-2814) was administered intraperitoneally at 100 µL per mouse. Images were acquired 10 min after substrate administration with a fixed exposure time of 5 s. Bioluminescence was quantified as total flux (photons per second) within manually defined regions of interest (ROIs) using AuraAnalysis software (v5.1.0; Spectral Instruments Imaging).

#### CD45 immunohistochemistry and quantification

Slides were taken from -80 °C and air-dried for 30 min at room temperature. A hydrophobic barrier was drawn around each section, and sections were post-fixed in 4% paraformaldehyde for 20 min. After three 5-min washes in TBS-T, endogenous peroxidase activity was quenched with 3% hydrogen peroxide in water for 5 min, and the sections were washed again (3 x 5 min, TBS-T). Sections were blocked in 5% normal donkey serum for 30 min at 4 °C, then incubated overnight in a humidified chamber with mouse monoclonal anti-human CD45 antibody (Biolegend, 304002 clone H130; 1:250). The next day, sections were washed (3 x 5 min, TBS-T) and incubated for 1 h at room temperature with SignalStain Boost IHC Detection Reagent (HRP, Mouse, #8125; Cell Signaling Technology). After another round of washes, signal was developed for 7 min with SignalStain DAB Substrate Kit (#8059; Cell Signaling Technology) and stopped in water. Sections were counterstained with Hematoxylin-1 (Fisher Healthcare, 220-101) for 30 s and rinsed in water until clear. Sections were dehydrated through graded ethanol (70%, 80%, 95%, 95%, 100%, 100%; 1 min each), cleared in xylene (2 x 1 min) and coverslipped with Permount mounting medium (Fisher Chemical, SP15-100). Slides were scanned on a Leica Aperio AT2 slide scanner (Leica Biosystems) at 20 x magnification.

Quantification was performed in QuPath (v0.5.1). For each section, the lung parenchyma was manually annotated by an investigator blinded to group assignment, and regions containing tissue folds or debris were excluded. CD45^+^ cells were identified using the Positive Cell Detection command. Results are reported as the percentage of CD45^+^ cells among total detected cells. A single lung section per mouse was analyzed, from 24 mice in total (control T, n = 4; constitutive CAR, n = 6; RADACL without radiation, n = 5; RADACL + radiation, n = 9).

One animal in the RADACL without radiation group was excluded from this quantification. During review of the stained slides, an investigator blinded to group assignment flagged the corresponding section because both the CD45-stained section and the hematoxylin and eosin-stained section from the same block appeared denser than the remaining sections in the run, consistent with a section cut thicker than the 5 µm nominal thickness. Increased section thickness inflates both the number of detected cells and the apparent CD45^+^ fraction, and this animal was therefore excluded. No other section showed this feature.

## Statistical analysis

Statistical analyses were performed using GraphPad Prism (v11.1.0) and R (v4.3). RNA-seq analyses were performed in R (v4.5). Exact sample sizes, replicates, and statistical tests are specified in the figure legends. Pairwise and one-sample t-tests were two-sided. P < 0.05 was considered statistically significant, except where an analysis-specific false discovery rate is indicated in the corresponding analysis section. For experiments using primary human immune cells, biological replicates represent independent donors. For animal experiments, n denotes individual mice. Technical replicates were averaged before statistical comparison across independent experiments. Data are summarized as arithmetic means with SD or SEM, or as geometric means with geometric SD for multiplicative measurements displayed on logarithmic scales, as specified in the figure legends. Areas under the curve (AUC) were calculated in GraphPad Prism by the trapezoidal method, with Y = 0 as the baseline and the experimentally observed time points as the integration interval. Where observation intervals differed, AUC was divided by the corresponding observation interval to obtain time-normalized AUC.

## Author Contributions

N.W.C. conceptualized the study and supervised the research. C.C., D.Z., M.G.F., K.T.R., G.M.A., S.J.L. and N.W.C. contributed to experimental design. C.C., D.Z., C.T., E.I., W.T.J., I.-C.W., V.H., Z.M., E.D., T.H.B., and N.W.C. executed cell engineering and in vitro experiments. C.C., C.T., E.I., M.G.F. and N.W.C. designed and conducted animal experiments. C.T. performed transcriptomic data analysis. C.C., D.Z., C.T., Z.M., G.M.A., S.J.L. and N.W.C. contributed to data analysis and interpretation. C.C., D.Z., C.T., S.J.L., and N.W.C. drafted and revised the manuscript.

## Data Availability

The data supporting the findings of this study are available within the article and its Supplementary Information. Transcriptomic sequencing data are deposited in Gene Expression Omnibus and made publicly available upon publication. Sequences of the synthetic promoter constructs used in this study are available in Supplementary Table 1. Upon publication, additional data supporting the findings of this study are available from the corresponding author upon reasonable request.

## Code Availability

Custom code used for transcriptomics analysis will be made publicly available in Zenodo upon publication.

## Acknowledgements

We thank Oscar Aguilar for providing reagents and helpful discussions related to the NK-cell studies, Stan Tamaki for providing reagents for tissue analysis, and Matthew Spitzer and James Meixiong for providing reagents and helpful discussions.

---

**Extended Data Figure 1.**
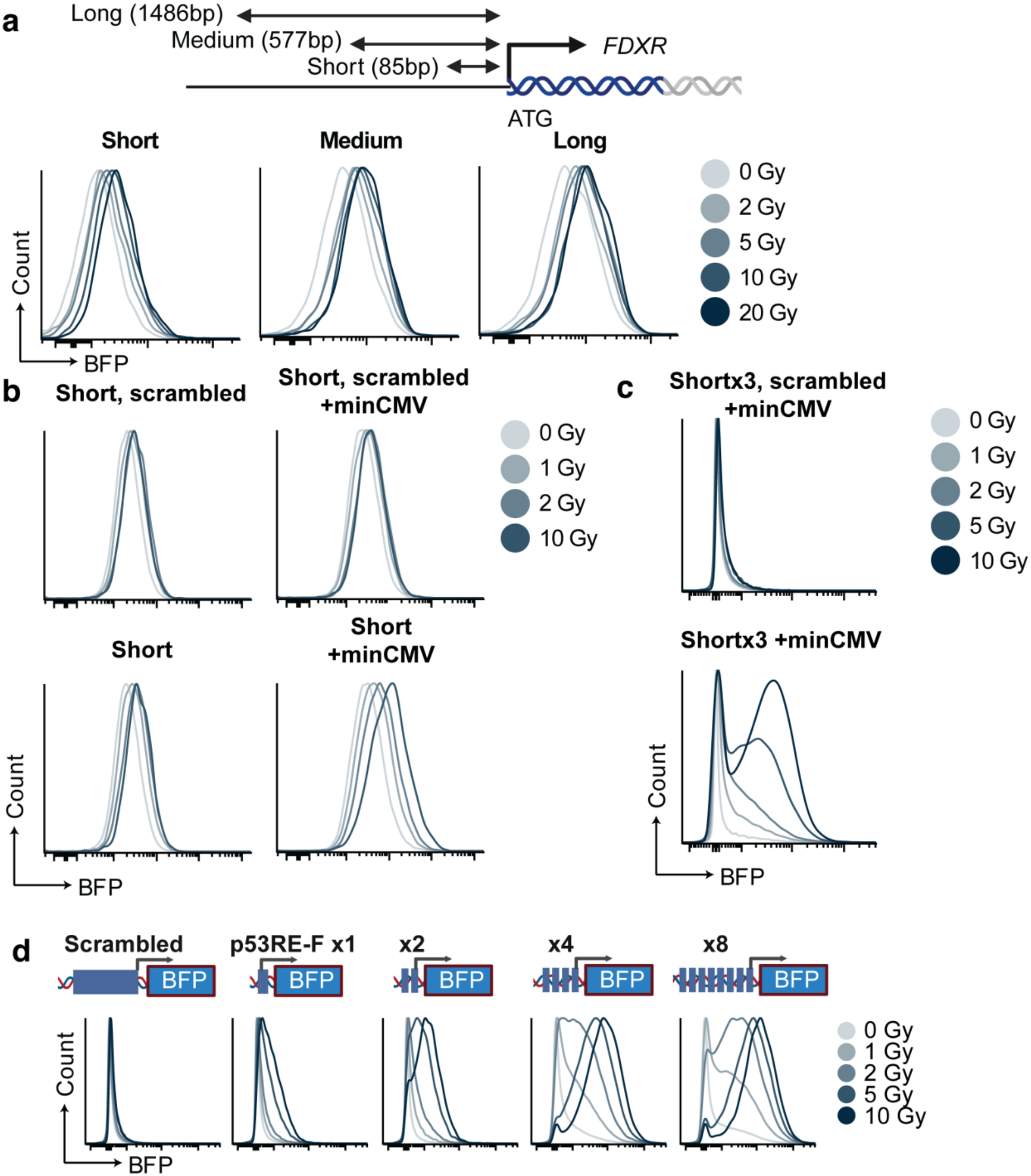
Development of the RADACL radiation-responsive transcriptional circuit. a, Regulatory fragments upstream of the *FDXR* gene, spanning 85 bp (short), 577 bp (medium), or 1486 bp (long) regions upstream of the start codon are shown. Created in BioRender. Cho, N. W. (2026) https://BioRender.com/e8q8m2t. The promoter fragments were used to construct lentiviral plasmids using the pHR’SIN:CSW backbone to drive BFP reporter expression. Human primary CD8+ T cells were lentivirally transduced with the indicated constructs, irradiated at the indicated doses, and analyzed by flow cytometry after 24 h. Representative data from one of two independent experiments are shown. **b,** BFP expression from the short fragment or its scrambled counterpart, with or without a minimal cytomegalovirus promoter (minCMV), 24 h after the indicated radiation doses. Representative data from one of two independent experiments are shown. **c,** Three tandem copies of the short fragment or its scrambled counterpart coupled to minCMV were evaluated for BFP expression 24 h after the indicated radiation doses. Representative data from one of two independent experiments are shown**. d,** Reporter designs for a scrambled control and one, two, four, or eight copies of p53RE-F (p53 response element from *FDXR*) followed by minCMV then the BFP coding sequence. Cells were analyzed for BFP expression 24 h after indicated doses of radiation. Representative data from one of two independent experiments are shown. Scrambled, x1 and x8 data are also shown in Figure 1b. BFP, blue fluorescent protein.

**Extended Data Figure 2.**
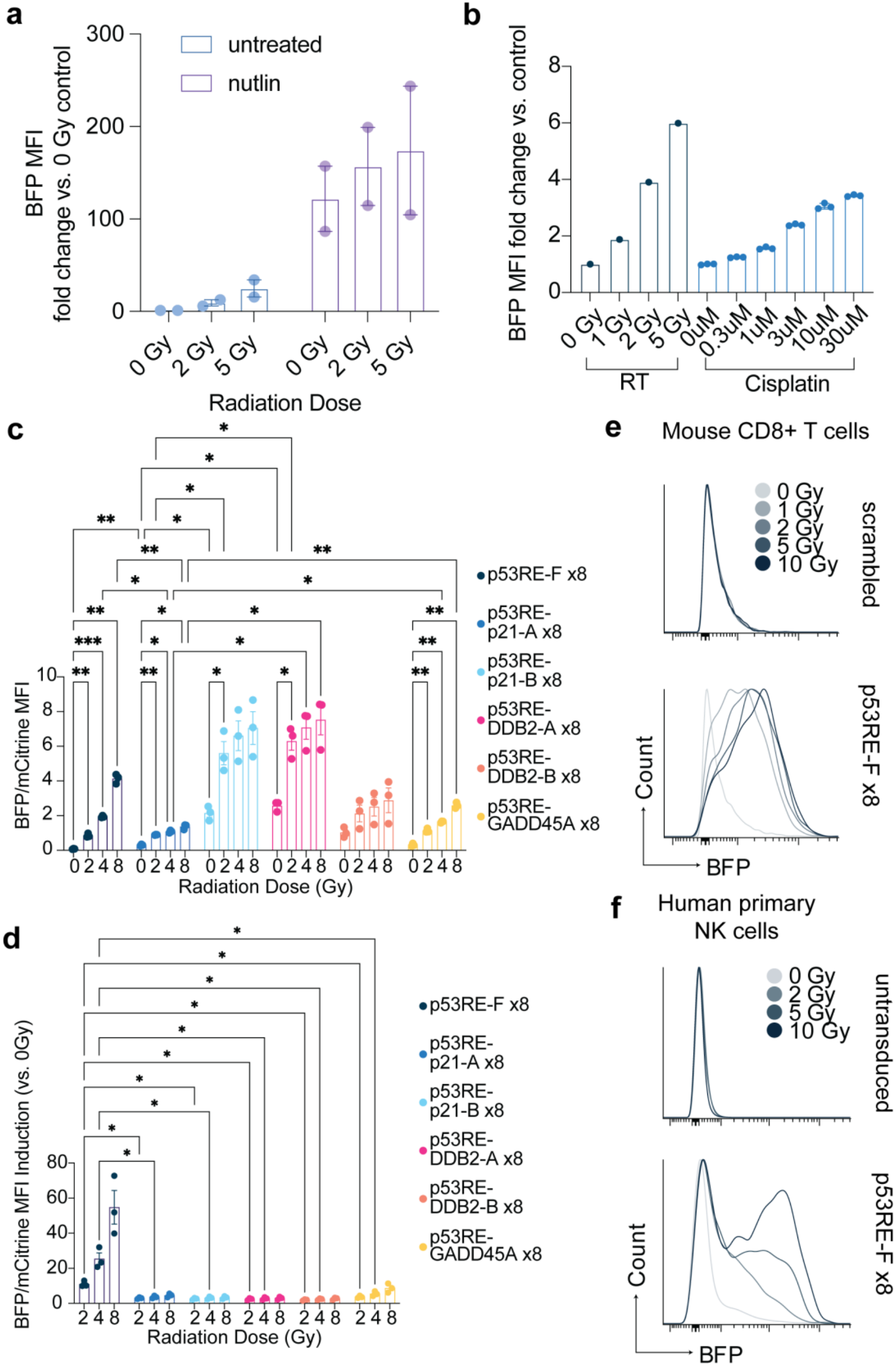
Alternative stimuli for RADACL promoter activity, alternative promoters, and activity in additional immune cell types. a, BFP MFI fold change at 24 h after 0, 2, or 5 Gy radiation with or without p53 activator nutlin (10 uM) in human CD8+ T cells transduced with the p53RE-Fx8→BFP reporter. Mean ±SEM of two independent experiments. **b,** Human CD8+ T cells were transduced with RADACL→CD19 CAR(v1) containing bicistronic expression of a BFP reporter, and treated with RT (radiation therapy) or cisplatin as indicated. BFP MFI fold change over 0 Gy or 0 uM cisplatin controls was analyzed 24 h later. Data represent technical replicates from one experiment. **c,** Quantification of radiation-inducible BFP MFI normalized to constitutive mCitrine MFI in transduced human CD8+ T cells 24 h after radiation. Constructs include radiation-responsive reporters containing 8x multiplexed p53REs from the promoter region of FDXR (p53RE-F), p21 (p53RE-p21-A or B), DDB2 (p53RE-A or B), or GADD45A (p53RE-GADD45A). Mean±SEM from three independent experiments shown. Statistics indicate two-way repeated measures ANOVA with Dunnett’s multiple comparisons tests comparing all dose levels and constructs, displaying significant tests. **d,** Samples from (c) analyzed as fold change over 0 Gy controls. Two-way repeated measures ANOVA with Dunnett’s multiple comparisons tests comparing constructs against p53RE-Fx8 at each radiation dose level, displaying significant tests. Bar and error represent mean±SEM. **e,** BFP expression in mouse splenic CD8+ T cells carrying scrambled or p53RE-Fx8→BFP reporters 24h after indicated doses of radiation. Data shown from one independent experiment. **f,** BFP expression in untransduced primary human natural killer (NK) cells or NK cells carrying p53RE-Fx8 24 h after indicated doses of radiation. Data shown from one independent experiment. MFI, median fluorescence intensity. *p<0.05; **p<0.01; ***p<0.001. BFP, Blue Fluorescent Protein; p53RE, p53 response element.

**Extended Data Figure 3.**
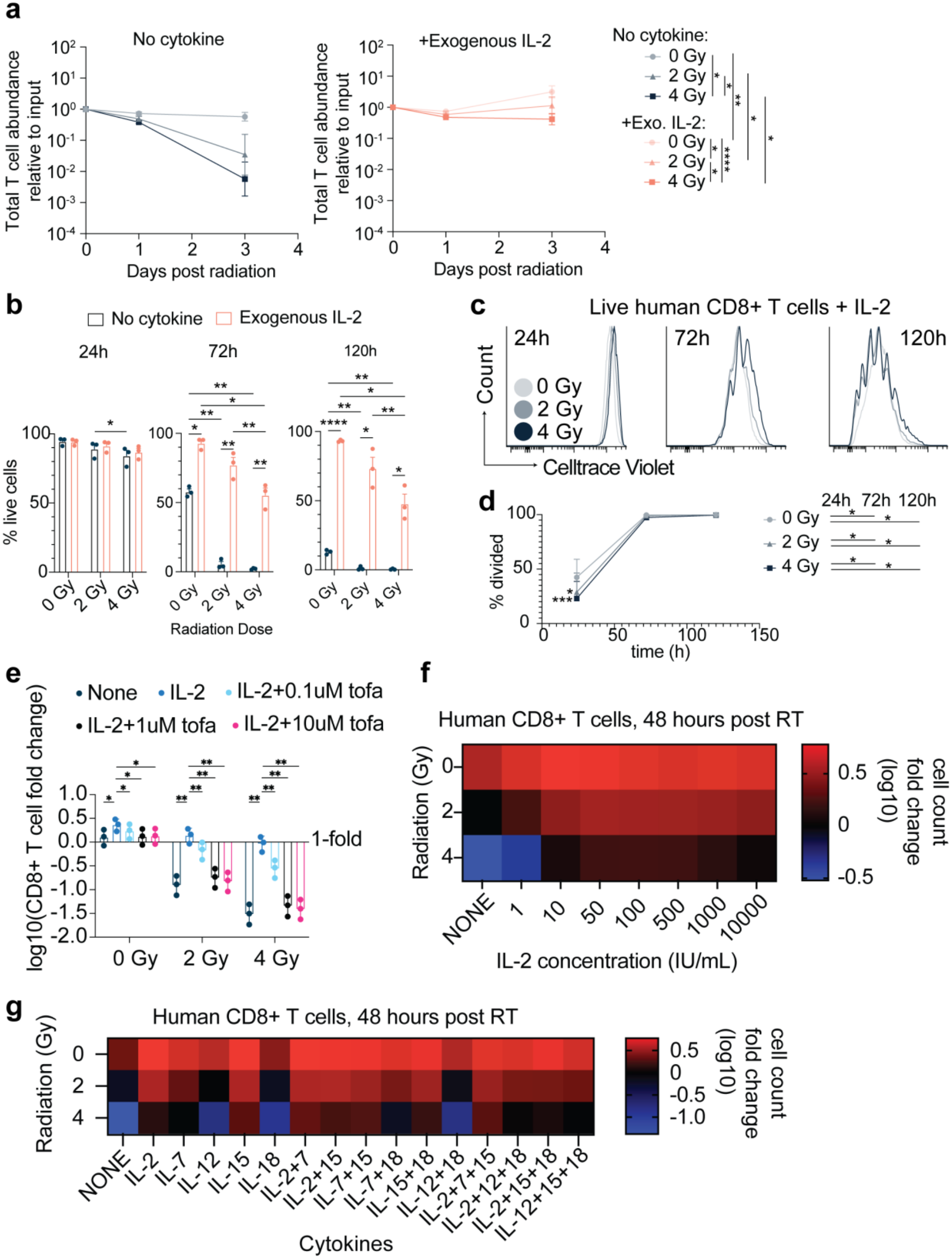
Cytokine support of T cell survival and proliferation following irradiation. a, Total human T cell abundance after 0, 2, or 4 Gy without exogenous cytokine supplementation in culture media (left), or with IL-2 supplementation (right). Line represents geometric mean, with geometric SD from 3 independent experiments. Statistical testing indicates two-way repeated measures ANOVA of log10-transformed day 3 T-cell fold change values followed by Tukey multiple comparisons, displaying significant tests. **b,** Live cell percentages quantified from human CD8+ T cells cultured with or without exogenous IL-2. 3 independent experiments showing mean±SEM. Statistics by two-way repeated measures ANOVA with Tukey’s multiple comparisons, showing significant tests. **c,d,** Representative CellTrace Violet dilution in live human CD8+ T cells cultured with IL-2 at 24, 72, and 120 h after irradiation (c), and the fraction of cells that divided (d). Mean±SEM from 3 independent experiments with two-way repeated measures ANOVA with Tukey’s multiple comparisons, displaying significant tests. **e,** Human CD8+ T cell abundance after 0, 2, or 4 Gy without IL-2, with IL-2 alone or with IL-2 plus indicated concentrations of tofacitinib (tofa), 48 h after radiation. Mean±SD from 3 independent experiments. Statistics represent two-way repeated measures ANOVA of log10 transformed values with Dunnett’s multiple comparison vs. IL-2 alone condition at each radiation dose. **f,** CD8+ T cell abundance 48 h after irradiation across an IL-2 titration of 1-10,000 IU/mL and a no cytokine control. Data represent mean of technical triplicates from one experiment. **g,** CD8+ T cell abundance 48 h after irradiation with indicated cytokines and their combinations (IL-2: 100U/mL; IL-7: 80ng/mL; IL-12: 10ng/mL; IL-15: 50ng/mL; IL-18: 50ng/mL). Data represent mean of technical triplicates from one experiment. For (f) and (g), heatmaps show log10 cell count fold changes relative to number of T cells seeded. Mean±SEM are shown unless otherwise indicated. *p<0.05; **p<0.01; ***p<0.001; ****p<0.0001.

**Extended Data Figure 4.**
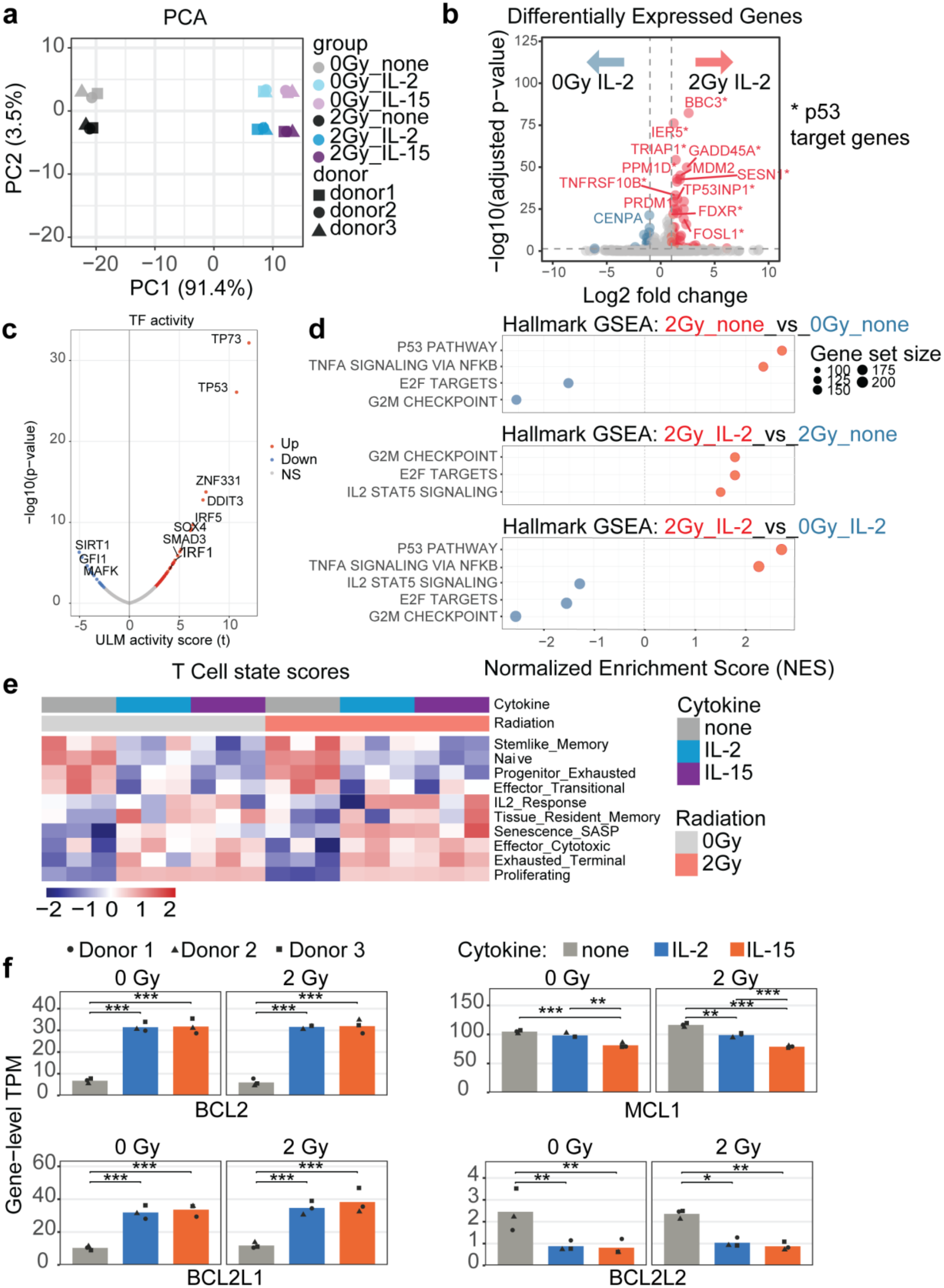
IL-2 supports T-cell survival following irradiation despite p53 transcriptional activation. a, Principal-component analysis (PCA) of bulk transcriptomic profiles of human CD8+ T cells 2 h after 0 or 2 Gy radiation with no exogenous cytokine in media (none), with exogenous IL-2, or exogenous IL-15. Colors identify treatment conditions, with different shading identifying radiation dose. Symbols identify individual T cell donors. **b,** Differential gene expression between cells receiving 0 or 2 Gy in cells cultured with exogenous IL-2. Positive log2 fold changes indicate higher expression after 2 Gy. Selected genes are labeled, with asterisk indicating genes which are direct transcriptional targets of p53. **c,** Inferred transcription factor (TF) activity between cells receiving 0 or 2 Gy in cells cultured with exogenous IL-2, plotted as univariate linear model (ULM) activity scores vs. -log10 P values. **d,** Hallmark gene set enrichment analyses comparing indicated conditions. Positive normalized enrichment scores indicate enrichment in the condition denoted in red, and negative scores indicate enrichment in the condition in blue. **e,** T cell state signature scores across radiation and cytokine conditions. **f,** Expression of *BCL2, BCL2L1, MCL1, and BCL2L2* in transcripts per million (TPM). Bars denote mean of 3 donors. Statistics: two-way repeated measures ANOVA on log2(TPM+1) with Greenhouse-Geisser correction, with post hoc testing of cytokines within each dose with Tukey correction. Samples were collected 2 h after irradiation or sham from n=3 donor CD8+ T cells. *p<0.05; **p<0.01; ***p<0.001.

**Extended Data Figure 5.**
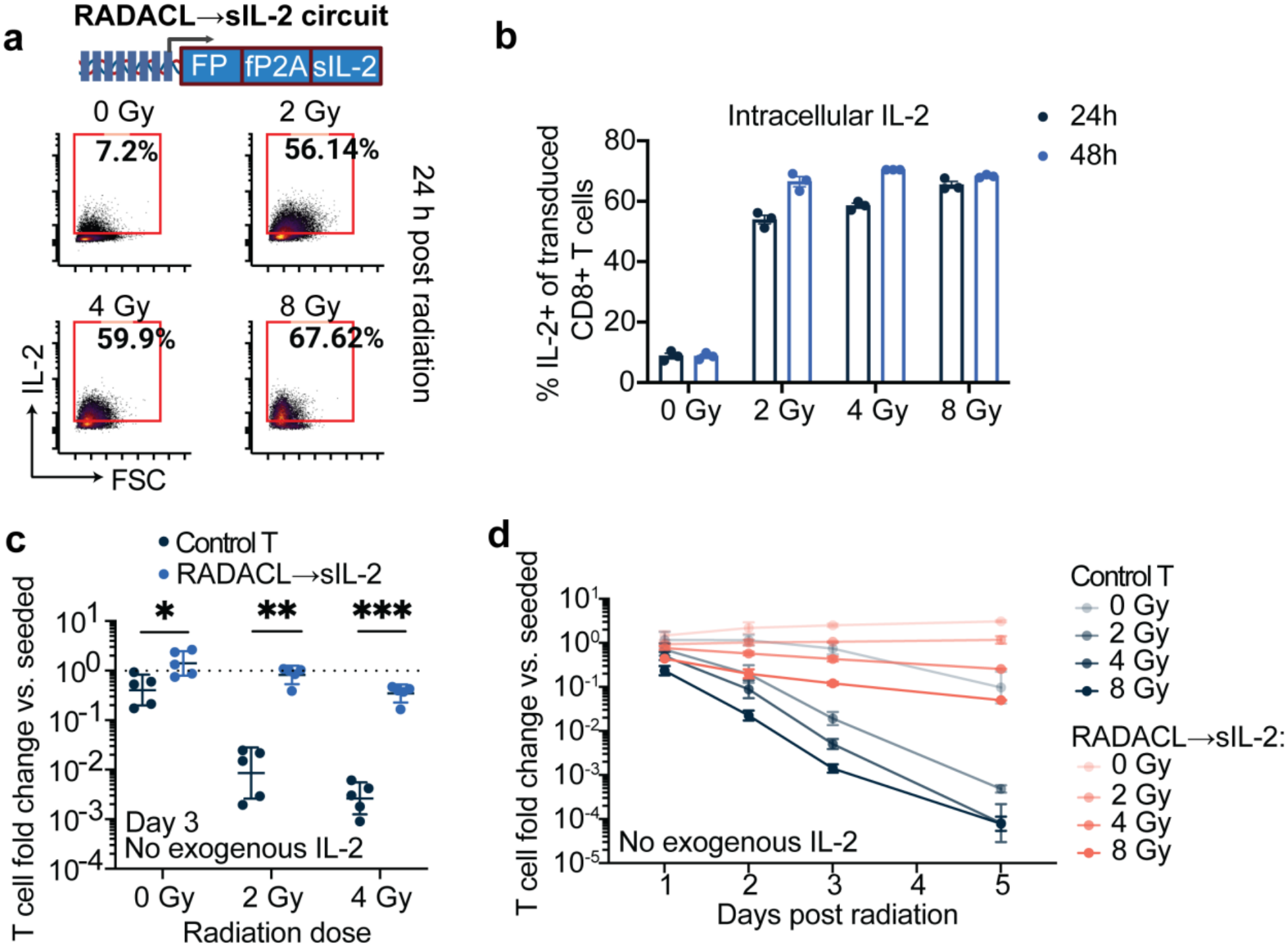
Construction and evaluation of the RADACL→IL-2 superkine circuit. a, RADACL→sIL-2 circuit design (RADACL→sIL-2(v1) was used) and intracellular flow cytometry biaxial plots 24 h after 0, 2, 4, or 8 Gy radiation. Numbers indicate the percentage of events within the displayed IL-2 positive gate, among circuit-transduced human CD8+ T cells. Representative technical replicate from one experiment is shown. **b,** IL-2-positive fractions among transduced CD8+ T cells at 24 and 48 h after irradiation. Bars and error represent mean ±SEM from 3 technical replicates from one experiment. **c,** T cell abundance relative to seeded T cell count 3 days post indicated doses of radiation in the absence of exogenous IL-2 in media. Geometric mean ± geometric SD from 5 independent experiments, analyzed by two-way RM ANOVA of log10-transformed values with Sidak multiple comparison testing. **d,** T cell abundance relative to seeded T cell count over 5 days in the absence of exogenous IL-2 in media. Geometric mean± geometric SD from 2 independent experiments are shown. FP, fluorescent protein.

**Extended Data Figure 6.**
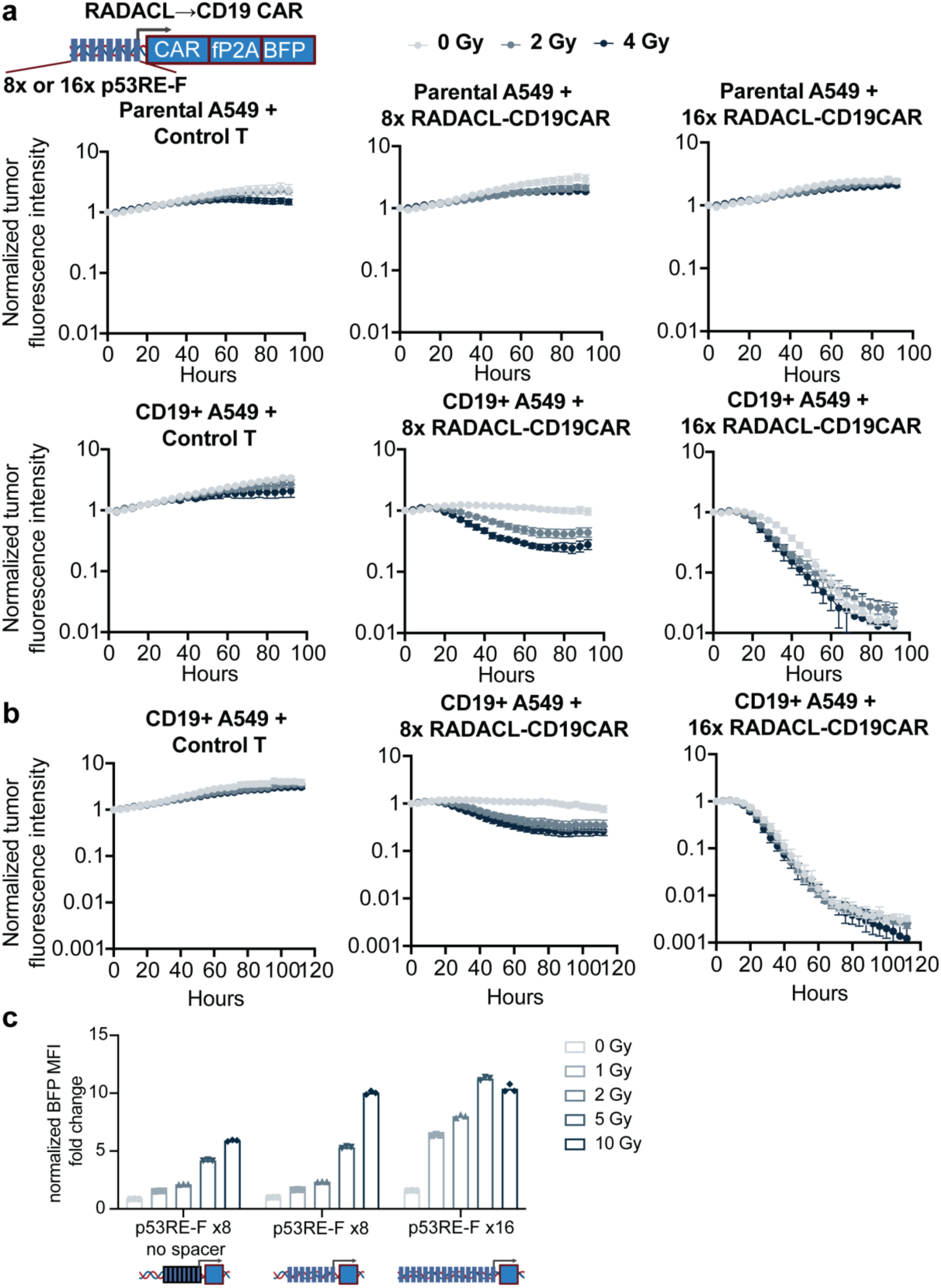
CD19-directed tumor killing by RADACL→CD19 CAR-T cells and impact of promoter response element architecture. a, RADACL→CD19 CAR circuit design and tumor fluorescence trajectories during Incucyte co-culture of parental or A549-CD19OE cells with control untransduced T cells or RADACL-T cells transduced with circuits carrying eight (RADACL→CD19 CAR(v2)) or sixteen copies (p53RE-Fx16→CD19 CAR(v2)) of p53RE-F. Colors indicate 0, 2, or 4 Gy radiation delivered to the coculture at time 0. Geometric mean with geometric SD from technical triplicates from one donor CD8+ T cells are shown. **b,** Corresponding co-cultures using a second T cell donor. **c,** BFP fluorescence for eight-copy p53RE-F with (RADACL→CD19 CAR(v2)) or without inter-element spacers (p53RE-Fx8 no spacer→CD19 CAR(v2)), or a sixteen-copy circuit (p53RE-Fx16→CD19 CAR(v2)) 24 h after the indicated radiation doses. Values are normalized to 0 Gy p53RE-F. Bars and error represent mean±SEM from technical triplicates from a single experiment. For all experiments, exogenous IL-2 was included in culture media (100IU/mL). BFP, blue fluorescent protein. MFI, median fluorescence intensity. fP2A, furin cleavage site-P2A linker.

**Extended Data Figure 7.**
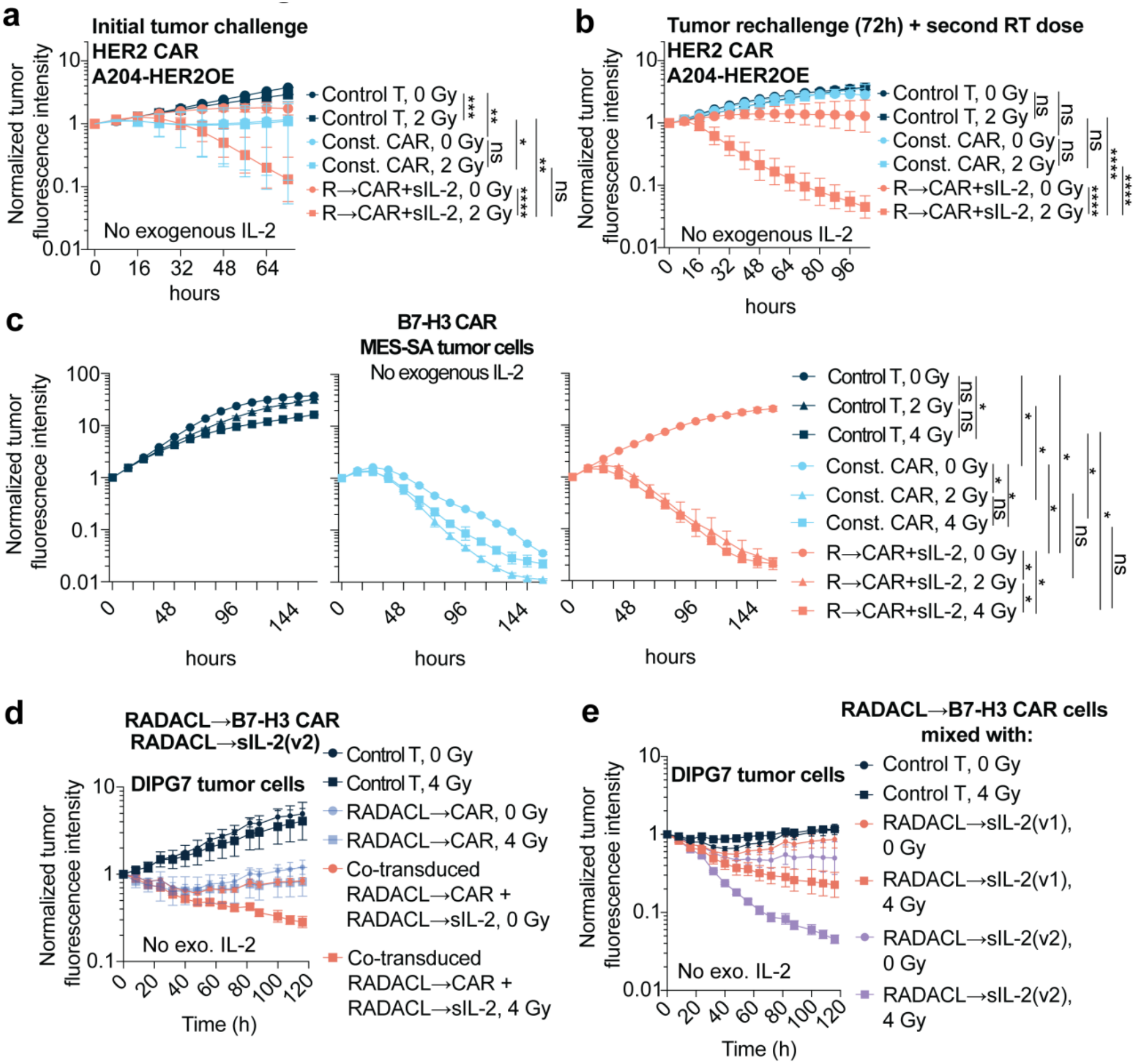
HER2 or B7-H3-directed tumor killing with co-transduced or mixed RADACL-T cells that combine RADACL→CAR and RADACL→sIL-2 circuits. a, b, A204-HER2OE tumor fluorescence on Incucyte during co-culture of indicated T cells (untransduced control T, constitutive HER2 CAR-T, or RADACL→HER2 CAR+sIL-2(v4)) during initial (a) or second (b) tumor challenge after 3 days with the same radiation dose (0 or 2 Gy) at each challenge. 3 independent experiments with two-way RM ANOVA of AUCs with Sidak multiple comparison tests. **c,** MES-SA tumor cells with endogenous B7-H3 expression were co-cultured with untransduced control T, constitutive B7-H3 CAR-T, or T cells co-transduced with RADACL→B7-H3 CAR and RADACL→sIL-2(v4) and tumor fluorescence was analyzed by Incucyte. 2 independent experiments with two-way RM ANOVA of AUCs with Tukey multiple comparison tests. **d, e,** DIPG7 tumor cells with endogenous B7-H3 expression were co-cultured with the indicated T cell products without exogenous IL-2 in culture media, with 0 or 4 Gy irradiation at time 0. For (d), control untransduced T cells, RADACL→B7-H3 CAR-T cells, or a population co-transduced with RADACL→B7-H3 CAR and RADACL→sIL-2(v2) were used. For (e), RADACL→B7-H3 CAR-T cells mixed with separately prepared control T cells or RADACL→sIL-2(v1) or RADACL→sIL-2(v2) T cells. All conditions in (e) contain the RADACL→B7-H3 CAR-T population. Data are geometric mean ± geometric SD of 3 technical replicates from one experiment. sIL-2, IL-2 superkine. R, RADACL. *p<0.05; **p<0.01; ***p<0.001; ****p<0.0001.

**Extended Data Figure 8.**
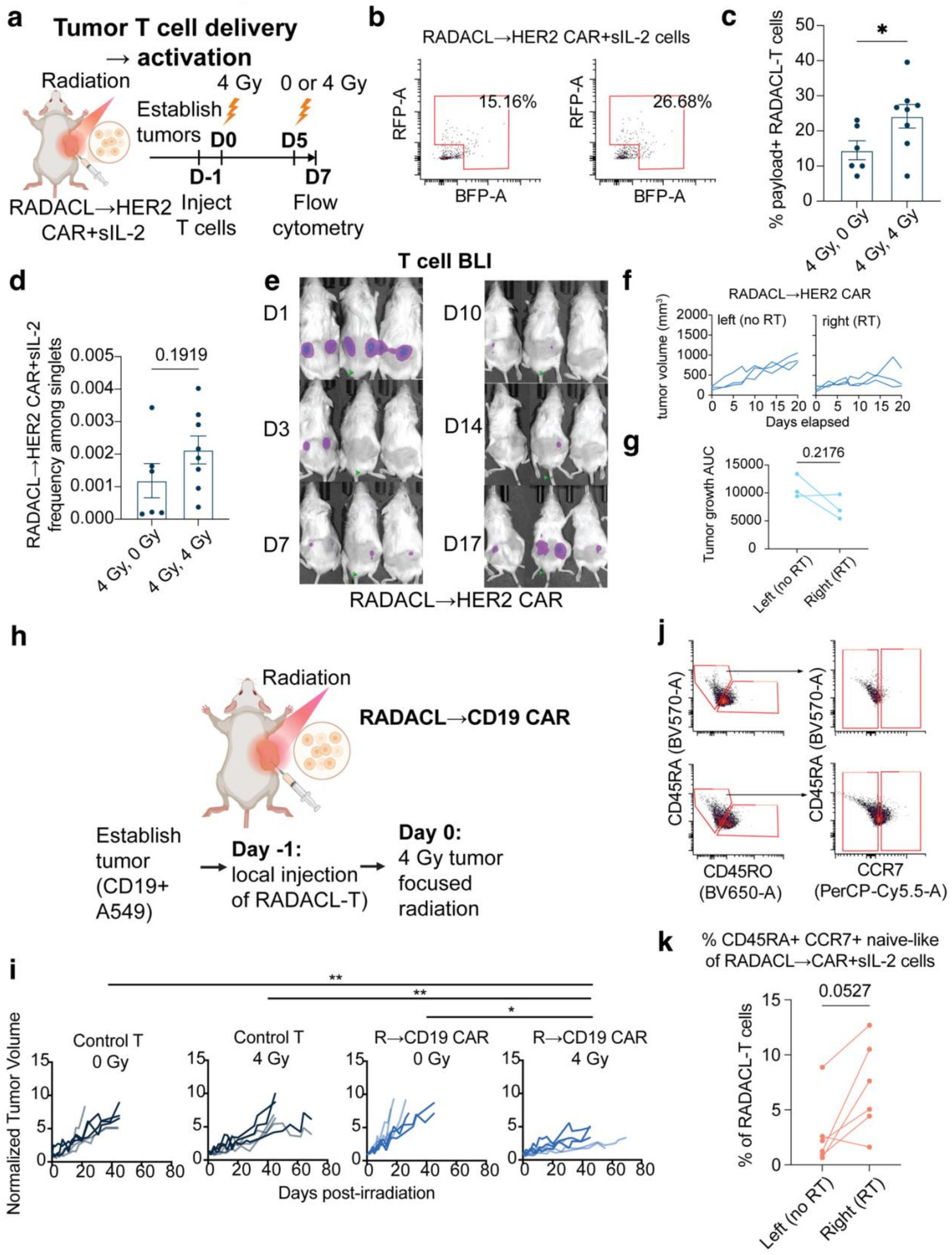
Spatiotemporal control of RADACL-T cells *in vivo*. a, Experimental design. A204-HER2OE cells were injected into a single flank in NSG mice, then RADACL→HER2 CAR+sIL-2 (co-transduced with RADACL→HER2 CAR and RADACL→sIL-2(v5)) cells were locally injected, followed by 4 Gy radiation one day later for all mice. 5 days later, 0 or 4 Gy radiation was delivered, followed by harvest of tumor for flow cytometry. n=6 and n=8 respectively for mice receiving 0 or 4 Gy as the second dose of radiation, from one experiment. Created in BioRender. Cho, N. W. (2026) https://BioRender.com/cfkj7fh. **b, c,** Samples from (a) with quantification of payload+ cells by BFP or RFP expression among RADACL→HER2 CAR and RADACL→sIL-2 co-transduced cells. In (b), representative biaxial plots of BFP (produced with HER2 CAR) and RFP (produced with sIL-2) are shown. Quantification of BFP or RFP+ cells are shown in (c). Mean±SEM with Welch’s t-test. **d,** Samples from (a) with quantification of frequency of RADACL→HER2 CAR and RADACL→sIL-2 co-transduced cells among singlet cells. Mean±SEM with Welch’s t-test. **e-g,** (e) shows T cell BLI of RADACL-T cells transduced with RADACL→HER2 CAR circuit. Luciferase-expressing T cells were injected into bilateral A204-HER2OE tumors on day -1, and the right tumor received 4 Gy radiation on days 0, 7, and 14. n=3 from one experiment. (f) shows Individual tumor growth curves (n=3) for left and right tumors, and (g) shows tumor growth AUC analyzed by paired t-test. **h,** Circuit design of RADACL→CD19 CAR(v2) and study schedule in mice bearing A549-CD19OE tumors. Untransduced control T or RADACL-T cells transduced with the CD19 CAR circuit were delivered locally, followed by a single dose of 4 Gy radiation 1 day later. Created in BioRender. Cho, N. W. (2026) https://BioRender.com/cfkj7fh. **i,** Individual tumor-volume trajectories normalized to the initial tumor volume at irradiation. Each line represents one mouse. Light colors indicate n=3 mice where 2.5 x 10^5^ transduced T cells were injected, and dark colors indicate n=3 mice where 1 x 10^6^ transduced T cells were injected; the corresponding total T cell numbers were matched and injected for control T cells. Statistics indicate two-way ANOVA of area under curve/unit time with Tukey’s multiple correction. **j, k,** Flow cytometry of RADACL→HER2 CAR+sIL-2 cells from day 20 tumors showing gating (j) and quantification as a percentage of total RADACL-T cells (k) for CD45RA+ CCR7+ naïve-like T cells. n=6 mice from experiment, with ratio-paired t test. *p<0.05; **p<0.01.

**Extended Data Figure 9.**
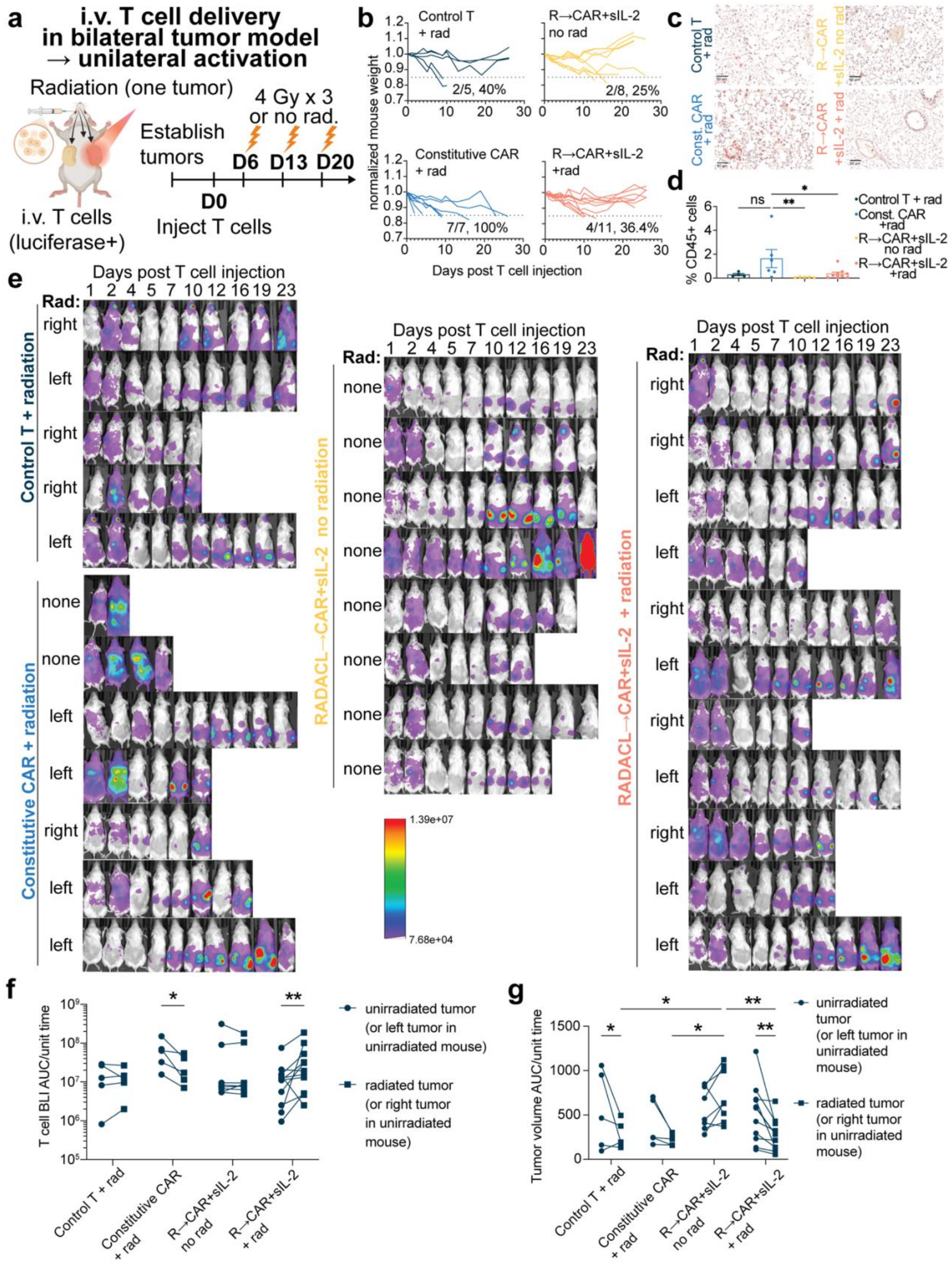
Systemic delivery of RADACL-T cells followed by activation with local radiation. a, Experimental design. Bilateral A204-HER2OE tumors were established in NSG mice, then T cells were injected intravenously (i.v.) on day 0 (D0). T cell types included control T cells, T cells with constitutive HER2 CAR, and RADACL→HER2 CAR+sIL-2(v5) co-transduced cells, with all T cells transduced with Luciferase reporter lentivirus. One randomized tumor in each mouse received 4 Gy on days D6, D13, and D20 (control T + rad, n=5; constitutive CAR + rad, n=7; RADACL + rad, n=11) along with an unirradiated RADACL group (RADACL no rad, n=8) from one experiment. Created in BioRender. Cho, N. W. (2026) https://BioRender.com/ao0l5t0. **b,** Normalized mouse weights for individual mice with dotted line representing 85%, with number and % of mice reaching endpoint from weight loss in each condition indicated. **c,** Representative lung histopathology with human CD45 staining from each condition, with CD45+ cell ROIs highlighted in red. **d,** Quantification of cells in lung that are CD45+ from mice with available tissue (Control T n=4; Constitutive CAR n=6; RADACL no radiation n=5; RADACL + radiation n=9). Mean±SEM with statistics indicating one-way ANOVA with Holm-Sidak post-hoc testing against the constitutive CAR condition. **e,** T cell BLI images for each mouse over the course of the experiment. The irradiated tumor laterality is indicated to the left of each image set. **f,** Paired T cell BLI time-averaged AUCs for mice randomized to unilateral radiation (Control T + rad, n=5; constitutive CAR + rad, n=5; RADACL + rad, n=11; or left vs. right tumor for unirradiated RADACL-T mice, n=8). Statistics indicate two-way repeated measures ANOVA of log10-transformed values, with Tukey’s post-hoc comparisons, displaying significant tests. **g,** Analysis as in (f) for Tumor volume time-averaged AUCs. Statistics indicate two-way repeated measures ANOVA with Tukey’s post-hoc comparisons, displaying significant tests. R, RADACL; rad, radiation; AUC, area under curve. *p<0.05; **p<0.01.

