## Supplementary Figure 1 for "Radiation-programmable T cells with cytoprotective armoring"

**A**

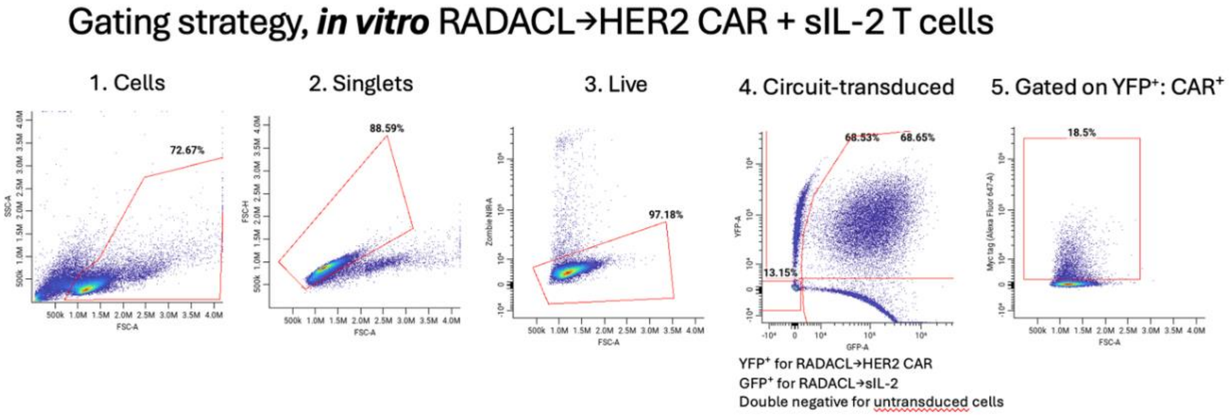


**B**

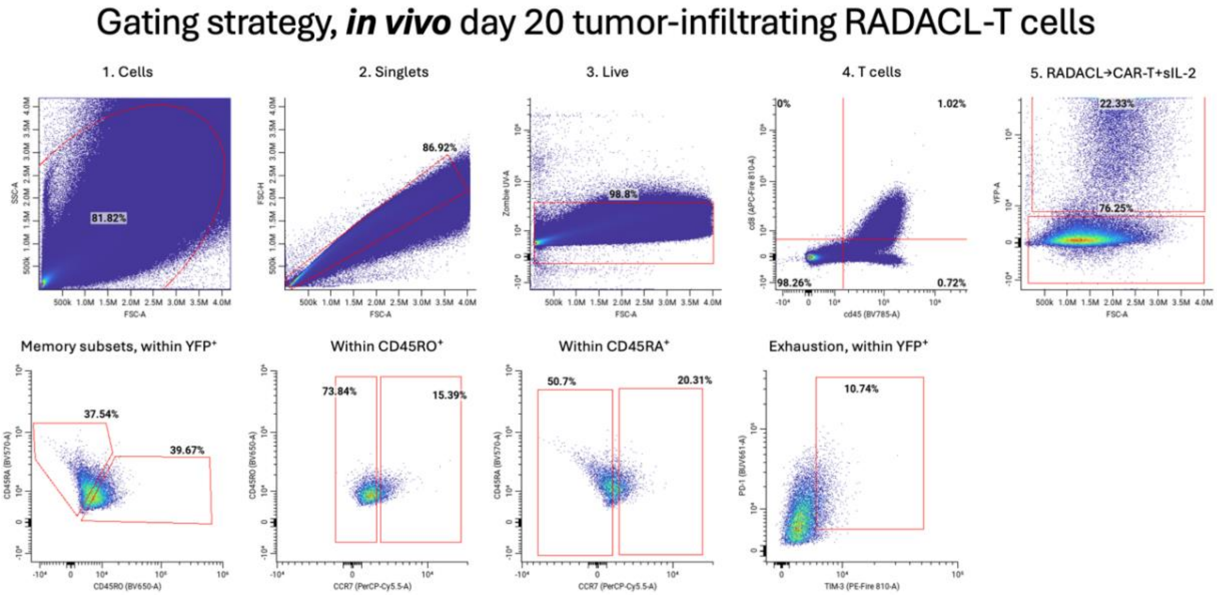

**A,** Representative gating for in vitro assays. Cells were identified by FSC-A versus SSC-A, followed by singlet gating on FSC-A versus FSC-H. Live cells were identified by exclusion of Zombie NIR viability dye. Because cultures comprised purified $CD8^+$ T cells, no lineage marker was used. Circuit-transduced cells were identified by their constitutive transduction reporters, and payload expression was quantified among transduced cells.

**B,** Representative gating for tumor-infiltrating T cells, shown for a day 20 A204-HER2OE tumor. Cells were identified by FSC-A versus SSC-A, followed by singlet gating on FSC-A versus FSC-H, and live cells were identified by exclusion of Zombie UV viability dye. Human T cells were identified as $CD45^+CD8^+$, and RADACL-T cells were identified by expression of the constitutive mCitrine transduction reporter, detected in the YFP channel. Within RADACL-T cells, $CD45RA^+$ and $CD45RO^+$ populations were resolved and each was split on CCR7 to define $CD45RO^+CCR7^+$ central memory-like and $CD45RA^+CCR7^+$ naive-like cells, quantified in Fig. 2i and Extended Data Fig. 8j,k. $PD\text{-}1^+TIM\text{-}3^+$ cells were gated among RADACL-T cells and quantified in Fig. 2k. Numbers indicate the percentage of events within each gate.
